# Synthetic ecteinascidins are transcription elongation inhibitors that combine BRCAness induction with DNA break formation to sensitize cancer cells to PARP inhibition

**DOI:** 10.64898/2026.11.26.769447

**Authors:** Julian Obid, Max Cigrang, Maguelone Nogaret, Clara Capelli, Anthony Hannus, Tao Ye, Matthieu Jung, Guillaume Davidson, María José Guillén, Pablo Avilés, Marcelo Lima Ribeiro, Carmen Cuevas, Frédéric Coin

**Author notes:** Co-first authors (Julian Obid, Max Cigrang).

## Abstract

PARP inhibitors (PARPi) exploit synthetic lethality with homologous recombination (HR) deficiency to treat BRCA1/2-mutated cancers, but their clinical utility is limited by the rarity of BRCA mutations and the frequent emergence of resistance. Here, we show that the clinically approved synthetic ecteinascidin lurbinectedin and its analog PM54 combine the reprogramming toward a BRCAness state with the induction of DNA breaks to sensitize cancer cells to PARPi. Using functional genomics, we find that ecteinascidins act as bona fide transcription elongation inhibitors, impairing RNA polymerase II processivity and redirecting 3’-end processing to intronic polyadenylation sites, which terminates transcription prematurely within gene bodies. This mechanism disproportionately depletes long HR and Fanconi anemia genes (including BRCA1 and BRCA2) across diverse cancer lineages. In parallel, ecteinascidins generate XPF-dependent DNA breaks at drug-bound active chromatin. PARP inhibition amplifies these breaks while HR deficiency prevents their repair, leading to extensive DNA damage and apoptosis. Consequently, sublethal ecteinascidin doses drive synthetic lethality with PARPi in HR-proficient models and overcome intrinsic and acquired PARPi resistance. These findings identify synthetic ecteinascidins as clinically available elongation inhibitors that combine, in a single molecule, the induction of a BRCAness state with the generation of DNA breaks, thereby expanding the efficacy of PARPi to HR-proficient cancer cells.

## Introduction

Poly(ADP-ribose) polymerase inhibitors (PARPi) have transformed the treatment of BRCA1/2-mutated cancers by exploiting the principle of synthetic lethality, whereby the simultaneous impairment of two complementary DNA repair pathways results in cell death, while disruption of either pathway alone is tolerated (McLornan et al., 2014; O’Neil et al., 2017; Gonçalves et al., 2026). As homologous recombination (HR) represents the critical pathway for the accurate repair of DNA double-strand breaks (DSBs) (Wright et al., 2018; Scully et al., 2019), cancer cells displaying HR deficiency (HRD) become reliant on PARP-mediated single-strand break (SSB) repair for survival (Bryant et al., 2005; Farmer et al., 2005; McCabe et al., 2006). Consequently, PARP inhibition in BRCA1/2-deficient tumors leads to the overwhelming accumulation of unrepaired DNA breaks and cell death (Murai et al., 2012; Lahiri et al., 2025; Ribeiro et al., 2025). Four PARPi (olaparib, rucaparib, niraparib, and talazoparib) are now approved across BRCA-mutated breast, ovarian, prostate, pancreatic and peritoneal cancers (Mirza et al., 2016; Litton et al., 2018; de Bono et al., 2020). Their reach, however, is narrow because BRCA1/2 mutations occur in only 5–15% of breast and ovarian cancers, and at even lower frequencies in other malignancies (Alsop et al., 2012; Armstrong et al., 2019; Oh et al., 2019). Consequently, the majority of tumors are HR-proficient and ineligible for PARPi treatment (Heeke et al., 2018; Knijnenburg et al., 2018; Xiao et al., 2021). Moreover, up to half of BRCA-mutated tumors intrinsically fail to respond to PARPi or acquire resistance during treatment (Fong et al., 2009; Kondrashova et al., 2017; Dias et al., 2021), limiting the broader applicability of PARPi-based therapies (Rose et al., 2020; Kim and Nam, 2022). Extending PARPi beyond BRCA-mutant disease and countering resistance mechanisms therefore represent major unmet therapeutic needs.

One strategy to overcome these limitations is to induce BRCAness, a functional HRD state that mimics BRCA1/2 loss in otherwise HR-proficient cells (Lord and Ashworth, 2016; Byrum et al., 2019). BRCAness can arise genetically, through alterations in other HR genes or components of the interstrand crosslink repair and Fanconi anemia (FA) pathways, but these events are themselves uncommon (Michl et al., 2016; Knijnenburg et al., 2018; Grellety et al., 2020). The more attractive route might be pharmacological, as a drug that switches HR off could convert an HR-proficient cell into a PARPi-sensitive one on demand (Abbotts et al., 2022). Previously explored approaches to induce pharmacological BRCAness include inhibitors of DNA damage response (DDR) kinases (Yazinski et al., 2017; Kim et al., 2020; Mak et al., 2020), of oncogenic signaling effectors (Li et al., 2017; Bizzaro et al., 2021; Rouault et al., 2025), and notably, of transcriptional regulators such as BRD4 or CDK12/13 that sustain HR gene expression (Yang et al., 2017; Sun et al., 2018; Orhan et al., 2024; Gui et al., 2025). HRD induction through inhibition of transcriptional regulators exploits a structural property of the repair genes themselves. A full-length transcript requires RNA polymerase II (RNAPII) to traverse an entire gene, with RNAPII processivity being actively maintained by elongation factors and kinases such as CDK12/13 (Fong et al., 2015; Liang et al., 2018; Aoi and Shilatifard, 2023), suppressing polyadenylation and cleavage within gene bodies (Dubbury et al., 2018; Chirackal Manavalan et al., 2019). When processivity falls, transcription prematurely terminates at intronic polyadenylation (IPA) sites that processive polymerase largely bypasses, yielding truncated, non-functional transcripts (Tian and Manley, 2017; Dubbury et al., 2018; Lee et al., 2018). Because this effect accumulates with the distance transcribed, inhibition of RNAPII processivity affects long genes hardest, including many HR and FA genes, which is why CDK12/13 or BET inhibitors deplete DNA repair transcripts and sensitize cells to PARPi (King et al., 2013; Sun et al., 2018; Quereda et al., 2019). However, these strategies remain largely preclinical, hampered by off-target activities and dose-limiting toxicities of these inhibitors (Nemunaitis et al., 2013; Amorim et al., 2016; Zhang et al., 2016). No clinically approved agent has yet been shown to induce a BRCAness state reliably across tumor types, leaving pharmacological HRD induction without a clinically available drug.

Ecteinascidins are marine-derived alkaloids with potent antitumor activity (Takebayashi et al., 2001; Leal et al., 2010). Lurbinectedin, a synthetic ecteinascidin (SynEct), is approved for small-cell lung cancer (Paz-Ares et al., 2025) and is in clinical trials for diverse other tumor types, including mesothelioma, breast cancer, and melanoma (Calles et al., 2025). Additionally, multiple clinical trials are evaluating combination regimens to enhance therapeutic benefits, including with immunotherapies and DNA damage response inhibitors (Poveda et al., 2022; Schultz et al., 2023; Paz-Ares et al., 2025). PM54, a next-generation SynEct with optimized structural features that may enhance selectivity and pharmacological properties, is currently under clinical evaluation in multiple advanced solid tumors (Cigrang et al., 2025). We previously demonstrated that SynEcts bind covalently to CpG-rich DNA and concentrate in open chromatin regions such as active promoters of oncogenes, inducing the formation of DNA breaks and disrupting transcriptional programs at nanomolar concentrations (Santamaría Nuñez et al., 2016; Costanzo et al., 2022; Cigrang et al., 2025). However, the mechanism by which SynEcts repress transcription, how this relates to their DNA-damaging activity, and whether both activities could cooperate to increase the antitumor response, remain unknown. Here, we show that lurbinectedin and PM54 combine two independent activities in a single molecule: the induction of DNA breaks and the inhibition of transcription elongation. The latter depletes long HR genes, thereby disabling the repair of the breaks generated by the former. Together, these activities potently sensitize cancer cells to PARPi. Using functional genomics, we demonstrate that SynEcts act as bona fide transcription elongation inhibitors that closely phenocopy CDK12/13 inhibition. SynEcts impair RNAPII processivity and redirect 3’-end processing to IPA sites, terminating transcription prematurely in proportion to gene length. Because HR and FA genes are exceptionally long and IPA-rich, this activity triggers a conserved, pan-cancer BRCAness and HRD state. Concurrently, as covalent DNA-binding agents, SynEcts generate XPF-dependent DNA breaks directly at drug-bound active chromatin. Through this two-pronged mechanism, combining SynEcts with PARPi amplifies these breaks at the same loci as transcriptionally induced HRD prevents their resolution, driving synthetic lethality in HR-proficient cancers and overcoming intrinsic and acquired PARPi resistance. Together, these findings establish SynEcts as clinically available elongation inhibitors that combine BRCAness induction with DNA break formation to expand PARPi efficacy beyond BRCA-mutant cancers.

## Results

### Transcriptional repression by synthetic ecteinascidins scales with gene length rather than promoter occupancy

We previously showed that synthetic ecteinascidins (SynEcts) bind DNA covalently within transcriptionally active chromatin and induce a strong collapse of oncogene expression (Cigrang et al., 2025). How they mechanistically repress transcription, however, has remained unresolved. We therefore asked whether drug promoter occupancy dictates which genes are silenced. Using 501mel melanoma cells as a model, we analysed previously published ATAC-seq and Chem-map data performed with biotinylated versions of the SynEcts lurbinectedin (Bio-Lurbi) and PM54 (Bio-PM54) to map their genomic binding sites (**Fig. 1a**) (Cigrang et al., 2025). Both SynEcts bound preferentially to CG-rich open chromatin, promoter drug enrichment strongly correlating with both ATAC-seq signal and GC content (**Supplementary Fig. 1a, b**). In parallel, we performed spike-in-normalized transient transcriptome sequencing (TT-seq) after 2, 4 and 6 h of high-dose Lurbi or PM54 treatment (10×IC50; **Fig. 1a** and **Supplementary Table 1**). Both SynEcts rapidly and progressively led to global transcriptional downregulation (**Fig. 1b**, **Supplementary Fig. 1c** and **Supplementary Table 2**), with PM54-treated cells displaying a faster and stronger collapse of nascent RNA synthesis. For most subsequent TT-seq analyses, we retained the 4 h time point for Lurbi and the 2 h time point for PM54 in order to compare both compounds before their transcriptional effects saturated. Surprisingly, promoter drug enrichment, promoter ATAC-seq signal and promoter GC content correlated only weakly or not at all with nascent RNA repression (**Fig. 1c** and **Supplementary Fig. 1d**). Basal gene expression correlated modestly with TT-seq downregulation, in line with the known sensitivity of highly expressed oncogenes to SynEcts. Strikingly, however, the feature that correlated most strongly with reduced transcription was gene length (**Fig. 1c, d**). When subdividing protein-coding genes with detectable basal expression into length deciles, nascent transcription decreased progressively with increasing gene length (**Fig. 1e, f**).

**Fig. 1.**
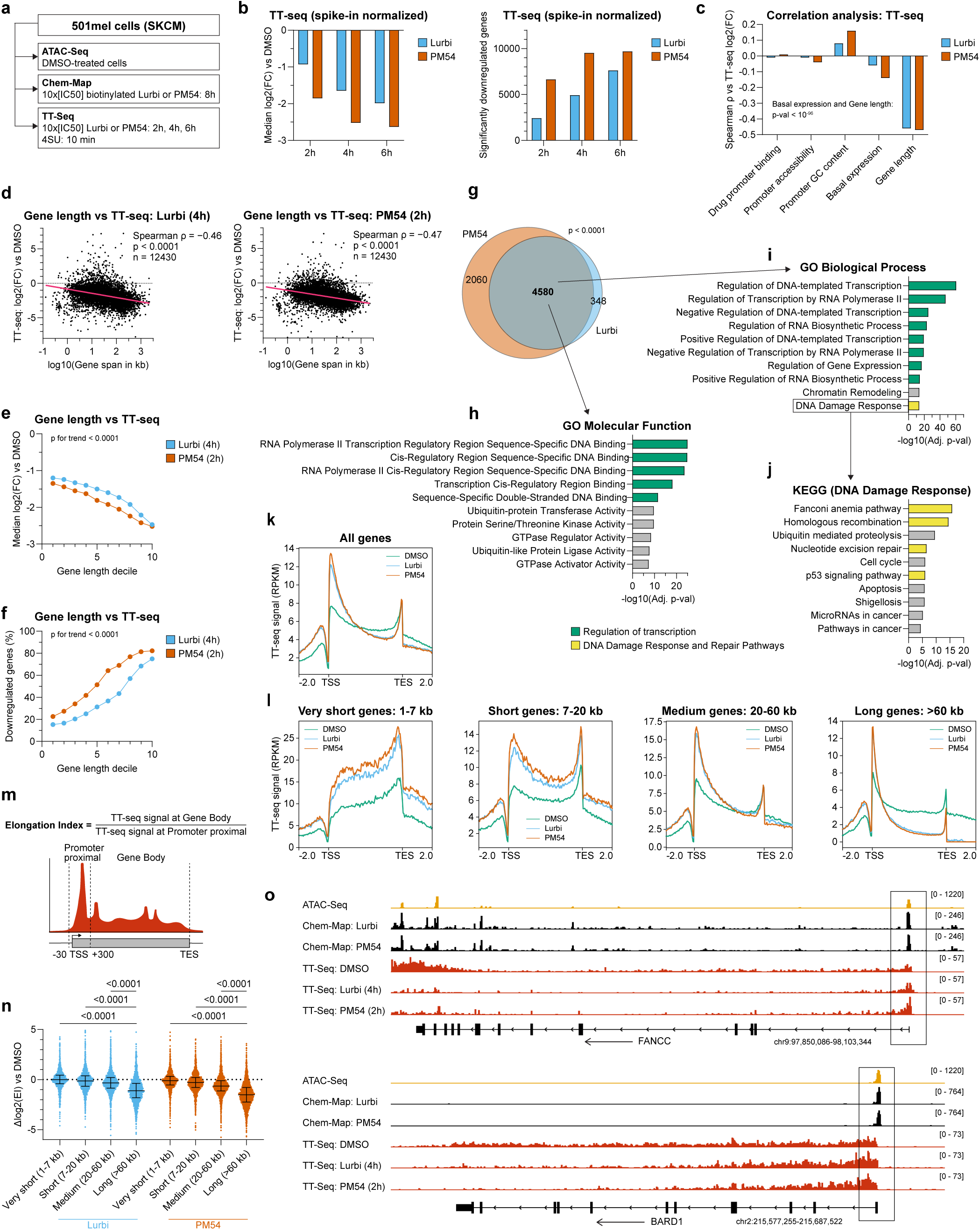
Ecteinascidins repress nascent transcription in proportion to gene length. **a**, Schematic of the experimental design. 501mel melanoma cells were profiled by ATAC-seq (DMSO-treated), by Chem-map with biotinylated lurbinectedin (Bio-Lurbi) or PM54 (Bio-PM54) for 8 h, and by transient transcriptome sequencing (TT-seq) after 2, 4 or 6 h of treatment with lurbinectedin (Lurbi) or PM54, followed by a 10-min 4-thiouridine (4sU) pulse and *Drosophila melanogaster* spike-in RNA. All drugs were used at 10×IC_50_ (IC_50_ values in **Supplementary Table 1**). Chem-map was performed in three biological replicates, ATAC-seq in two, and TT-seq in two (three for Lurbi 2 h). Unless otherwise indicated, spike-in normalized TT-seq data are shown for 4 h of Lurbi and 2 h of PM54, and only protein-coding genes were considered (*n* = 16,149 detected genes). **b**, Median change in global nascent transcription relative to DMSO (TT-seq log2 fold change (FC); left) and number of significantly downregulated genes (adjusted *P* < 0.01; right) at each time point. **c**, Spearman correlation coefficients (ρ) between TT-seq log2(FC) and promoter drug binding, promoter accessibility, promoter GC content, basal expression, and gene length (*n* = 12,242–12,430 genes). Basal expression levels and gene length display P < 0.0001 (two-sided). **d**, TT-seq log2(FC) plotted against gene span, with linear fit and Spearman correlation indicated. **e**,**f**, Median TT-seq log2(FC) (**e**) and percentage of significantly downregulated genes (**f**) in each decile of increasing gene length. Only genes with detectable basal nascent transcription levels were considered (TPM > 0.1 and gene length > 1 kb; n = 9,415). P values for trend were calculated by Jonckheere–Terpstra (**e**) and Cochran–Armitage (**f**) tests. **g**, Venn diagram of the genes significantly downregulated by Lurbi and PM54. The overlap was tested by hypergeometric test. **h**–**j**, Gene Ontology (GO) molecular functions (**h**) and biological processes (**i**) enriched among the 4,580 genes downregulated by both drugs, and KEGG pathways enriched among those annotated to the DNA damage response (**j**). **k**,**l**, Average TT-seq metagene profiles across all genes with detectable basal nascent transcription levels (as defined in **e**-**f**, *n* = 9,415) (**k**) and across those genes grouped by length (**l**): very short (1–7 kb; *n* = 1,398), short (7–20 kb; *n* = 2,318), medium (20–60 kb; *n* = 3,135) and long (> 60 kb; *n* = 2,564). These are library-normalized TT-seq metagene profiles, which describe how nascent transcription is distributed along a gene rather than absolute levels. **m**, Schematic of the elongation index (EI), the ratio of TT-seq signal in the gene body (TSS + 300 bp to TES) to that in the promoter-proximal region (−30 to +300 bp relative to TSS). **n**, Change in EI relative to DMSO (Δlog_2_EI) for each gene-length class. Lines show the median and interquartile range, and *P* values were calculated by Kruskal–Wallis test with Dunn’s multiple-comparisons test against long genes. **o**, Genome browser tracks of ATAC-seq, Chem-map and TT-seq signal at the *FANCC* and *BARD1* genes. Boxes highlight the promoter regions.

We next asked which functional gene classes were most affected. Gene Ontology (GO) analysis of the 4,580 genes commonly downregulated by Lurbi and PM54 (**Fig. 1g**) revealed a strong enrichment of terms associated with transcription regulation (**Fig. 1h, i**), as well as the DNA damage response (**Fig. 1i**), among which Fanconi anemia (FA) pathway and homologous recombination (HR) repair factors were particularly enriched (**Fig. 1j**). Compared to housekeeping (HK) genes or other DNA repair pathways such as nucleotide excision repair (NER), HR and FA genes displayed a markedly stronger transcriptional collapse (**Supplementary Fig. 1e, f; Supplementary Table 3**), consistent with HR and FA genes being substantially longer (**Supplementary Fig. 1g**). Suspecting a transcription elongation defect, we stratified expressed protein-coding genes into very short (1–7 kb), short (7–20 kb), medium (20– 60 kb) and long (> 60 kb) classes. Whereas only 16–24% of very short genes were downregulated by SynEcts, 70–80% of long genes were significantly repressed (**Supplementary Fig. 1h, i**). We next plotted library-normalized TT-seq metagene profiles (**Fig. 1k, l**). The relative nascent transcription level was maintained from the transcription start site (TSS) to the transcription end site (TES) in very short and short genes, but in medium and especially in long genes it was elevated near the TSS and declined across the gene body, falling below DMSO levels toward the TES (**Fig. 1l**). To quantify this polarity for each gene, we defined the elongation index (EI) as the ratio of TT-seq signal in the gene body to that in the promoter-proximal region (**Fig. 1m**). In very short and short genes, the change in EI relative to DMSO (Δlog2(EI)) remained close to zero (**Fig. 1n**). In long genes, by contrast, Δlog2(EI) was strongly negative (**Fig. 1n**), reflecting a marked depletion of nascent transcription in gene bodies relative to promoters. This was particularly evident at long HR and FA genes such as *FANCC* and *BARD1*, which retained normal or elevated TT-seq signals at their drug-bound promoters but showed a marked drop in signal from 5’-to-3’ ends (**Fig. 1o**). By contrast, short HK genes such as *ACTB* maintained transcription across the entire gene despite strong drug binding (**Supplementary Fig. 1j**).

Taken together, these data indicate that although SynEcts preferentially bind CG-rich open promoters, their transcriptional repression is governed by gene length rather than promoter occupancy. Nascent RNA synthesis is lost progressively along gene bodies, accumulating with transcribed distance and silencing long genes such as those of the HR and FA pathways most severely, consistent with a defect in transcriptional elongation.

### Synthetic ecteinascidins impair elongating RNA polymerase II processivity

To test whether RNA polymerase II (RNAPII) distribution itself was affected, we performed CUT&Tag for total RNAPII (RPB1), its serine 2- and serine 5-phosphorylated forms (Ser2P and Ser5P), and H3K27ac ChIP-Seq (**Supplementary Fig. 2a**). In SynEct-treated 501mel cells, total RNAPII occupancy rose across the entire gene in very short and short genes, whereas in medium and long genes it remained enriched at the TSS but declined progressively across the gene body, falling below DMSO levels and reaching its lowest values toward the TES (**Fig. 2a**). We next quantified Ser2P, which marks productively elongating RNAPII, across gene bodies. Ser2P occupancy behaved oppositely at the two ends of the length spectrum, increasing in very short and short genes but decreasing markedly across gene bodies and 3’ ends of medium and long genes (**Fig. 2b**), consistent with a loss of productive elongation. By contrast, Ser5P, which marks initiating and promoter-proximal RNAPII, was enriched around TSS regions across all four length classes (**Supplementary Fig. 2b**). This redistribution of RNAPII was evident at the long HR genes *BRCA1* and *BRCA2*, where total RNAPII occupancy was progressively lost across the gene body in SynEct-treated cells, concomitantly with a loss of TT-seq signal (**Fig. 2c**). Ser5P was enriched at the *BRCA1* and *BRCA2* promoters in treated cells, whereas Ser2P was strongly depleted throughout their gene bodies (**Fig. 2d**), indicating that SynEcts leave transcription initiation intact while impairing productive elongation across long genes. Since transcription initiation appeared unaffected, we next asked whether SynEcts altered the chromatin state of target promoters. H3K27ac was not reduced, but rather moderately increased around TSS regions upon treatment (**Supplementary Fig. 2c**). This excludes a loss of promoter acetylation as the cause of transcriptional repression and agrees with earlier reports that ecteinascidins leave promoter histone hyperacetylation unaltered (Jin et al., 2000; Friedman et al., 2002). Since H3K27ac has been reported to increase when RNAPII stalls at promoters, including upon pharmacological inhibition of elongation (Mann et al., 2025), this gain provided a further indication that RNAPII residence at promoters was increased upon SynEct treatment. To quantify the balance between promoter-proximal and elongating RNAPII, we calculated for each gene the retention index (RI), defined as the ratio of promoter-proximal Ser5P to gene-body Ser2P (**Fig. 2e**). Upon SynEct treatment, the change in RI relative to DMSO (Δlog2(RI)) shifted in opposite directions depending on gene length. Δlog2(RI) was slightly negative in very short genes, remained near zero in short genes, and increased in medium and long genes (**Fig. 2f**). The balance between initiated and elongating RNAPII therefore shifted progressively with the distance to be transcribed. To test whether these changes in RNAPII distribution were reflected in nascent transcription of the same genes, we compared Δlog2(RI) with the TT-seq-derived Δlog2(EI) across all expressed genes. The two metrics were significantly inversely correlated (**Supplementary Fig. 2d**). Genes with the strongest shift toward promoter-proximal RNAPII retention were thus those in which nascent transcription was most reduced across the gene body. Consistent with their greater length, HR and FA genes displayed a significantly higher Δlog2(RI) and lower Δlog2(EI) than HK genes (**Supplementary Fig. 2e**). Furthermore, treating cells with THZ531, an inhibitor of the elongation kinases CDK12 and CDK13 (Zhang et al., 2016; Dubbury et al., 2018; Krajewska et al., 2019; Quereda et al., 2019), caused a similar 5’-to-3’ depletion of total RNAPII and loss of gene-body Ser2P in medium and long genes (**Supplementary Fig. 2f, g**).

**Fig. 2.**
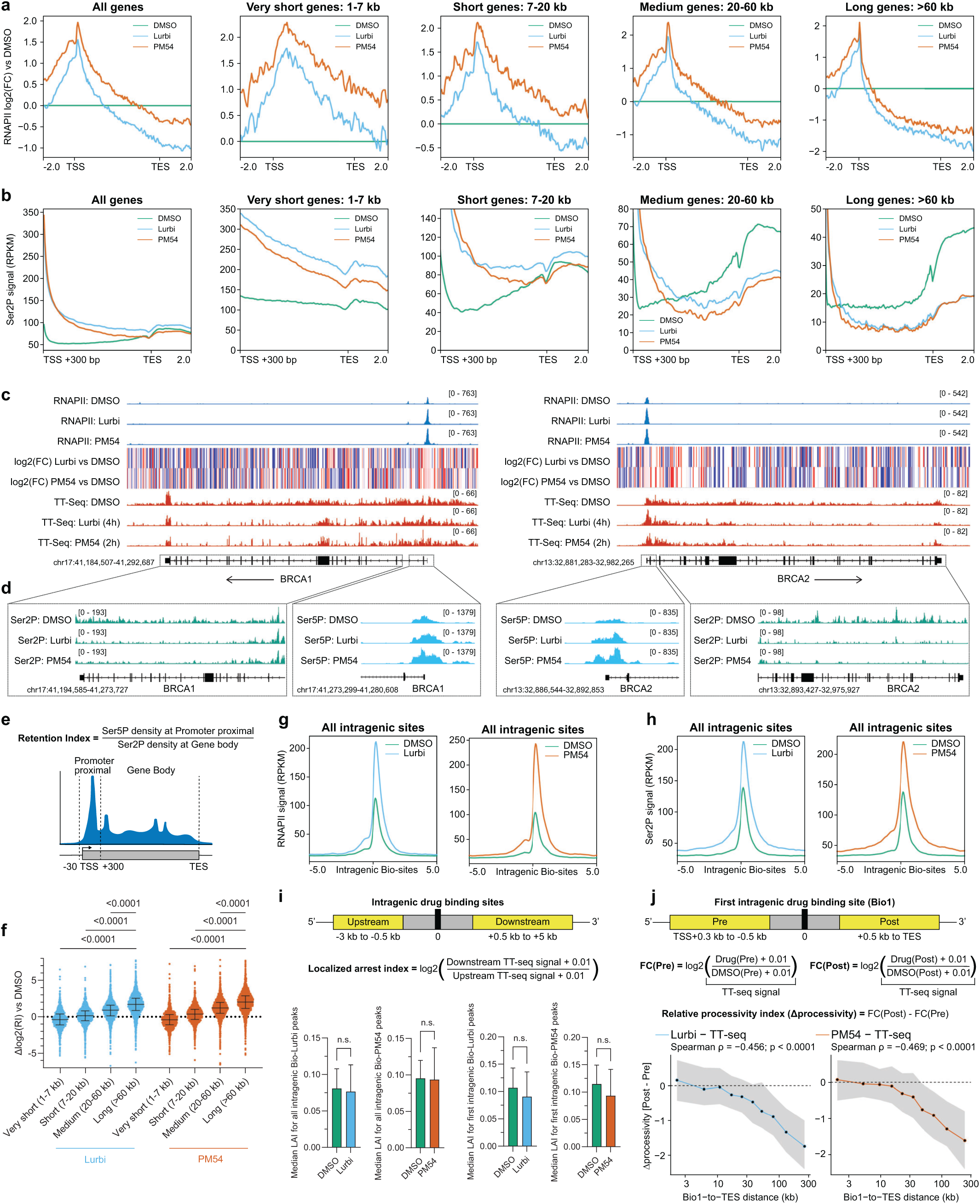
Ecteinascidins reduce RNA polymerase II processivity and deplete elongating polymerase from long genes. 501mel cells were treated with Lurbi or PM54 at 10×IC_50_ for 8 h for CUT&Tag, or as in Fig. 1 for TT-seq and Chem-map (schematic of the experimental design in **Supplementary Fig. 2a**). CUT&Tag and TT-seq were performed in two biological replicates, and Chem-map in three. Genes and length classes are as defined in Fig. 1 unless stated otherwise. **a**, Metagene profiles of average change in total RNA polymerase II (RNAPII) occupancy relative to DMSO (CUT&Tag log2(FC)) across all expressed genes and the four gene-length classes. **b**, Metagene profiles of average occupancy of RNAPII phosphorylated at serine 2 of its C-terminal domain (Ser2P) at gene body regions (TSS + 300 to TES) across the same gene groups. **c**,**d**, Genome browser tracks at *BRCA1* and *BRCA2* showing total RNAPII, the change in RNAPII occupancy (log2(FC) vs DMSO; red, gain; blue, loss) and TT-seq signal (**c**), with enlarged views of RNAPII phosphorylated at serine 5 (Ser5P) at promoter regions and of Ser2P in gene bodies (**d**). **e**, Schematic of the retention index (RI), the ratio of promoter-proximal Ser5P to gene-body Ser2P. **f**, Change in RI relative to DMSO (Δlog_2_RI) for each gene-length class. Lines show the median and interquartile range, and *P* values were calculated by Kruskal–Wallis test with Dunn’s multiple-comparisons test against long genes. **g,h**, Metagene profiles of average RNAPII (**g**) and Ser2P (**h**) occupancy in DMSO-, Lurbi- or PM54-treated cells centered on drug-binding sites within gene bodies (5,287 Bio-Lurbi and 5,572 Bio-PM54 peaks). **i**, Localized arrest index (LAI), defined as the log2(ratio) of TT-seq signal downstream to upstream of a drug-binding site, at all gene body sites and at the first gene body site of each gene. Bars show the median with its 95% confidence interval, and *P* values were calculated by Wilcoxon signed-rank test comparing each site in treated and DMSO-treated cells. **j**, Top, schematic and definition of the relative processivity index (Δprocessivity), which quantifies the change in nascent transcription downstream versus upstream of the first intragenic drug-binding site (Bio1). For each gene, drug-induced TT-seq fold changes relative to DMSO were calculated in the gene-body segment upstream of Bio1 (FC(Pre), from TSS + 0.3 kb to 0.5 kb upstream of Bio1) and in the remaining gene-body segment downstream of Bio1 (FC(Post), from 0.5 kb downstream of Bio1 to the TES), with Δprocessivity = FC(Post) - FC(Pre). Bottom, Δprocessivity plotted as a function of the remaining distance from Bio1 to the TES. Points and shaded ribbons represent the median and interquartile range for each distance decile, respectively, with two-sided Spearman correlations (ρ and P values) indicated.

We next asked whether DNA-bound drug within gene bodies impedes elongating polymerase. Consistent with this, RNAPII and Ser2P occupancy locally increased around intragenic drug binding sites upon SynEct treatment (**Fig. 2g, h**). The distribution of these drug-binding sites was itself length-dependent: the proportion of Chem-map peaks located within gene bodies rather than at promoters or TES regions rose from ~40% in very short genes to ~59% in long genes (**Supplementary Fig. 2h**). Moreover, whereas ~21% of very short genes contained at least one intragenic binding site and ~6% contained two or more, these proportions rose to ~39% and ~17%, respectively, among long genes (**Supplementary Fig. 2i**). To determine whether drug-binding sites caused local arrest of nascent transcription, we defined the localized arrest index (LAI) as the ratio of TT-seq signal immediately downstream to upstream of intragenic drug peaks (**Fig. 2i**). Strikingly, nascent transcription was not significantly reduced downstream relative to upstream of drug-binding sites, either across all intragenic peaks or at the first intragenic peak (Bio1) of each gene (**Fig. 2i**), indicating no local loss of read-through. We next compared the drug-induced change in TT-seq signal across the entire gene-body segment downstream of Bio1 with that upstream, a metric we defined as the relative processivity index (**Fig. 2j**). This downstream loss depended strongly on how much of the gene remained to be transcribed: Δprocessivity was near zero when Bio1 lay within ~20 kb of the TES, and became progressively more negative as the remaining distance to the TES increased beyond 20 kb (**Fig. 2j**). In conclusion, our data suggest that SynEcts do not impair transcription initiation. Instead, we observed that productive elongation fails in long genes, implicating reduced RNAPII processivity as the basis of length-dependent repression.

### Premature intronic polyadenylation drives length-dependent repression and selectively silences HR and FA genes

Impaired RNAPII processivity has been shown to result in nascent transcripts being prematurely cleaved and polyadenylated at intronic polyadenylation (IPA) sites that processive polymerases normally bypass, terminating transcription within the gene body (Chirackal Manavalan et al., 2019; Krajewska et al., 2019). This has been most clearly demonstrated for CDK12/13 inhibition, under which genes carrying numerous IPA sites, such as long DNA repair genes, yield truncated rather than full-length transcripts (Dubbury et al., 2018; Krajewska et al., 2019; Quereda et al., 2019). Since SynEcts similarly impair RNAPII processivity, we asked whether they may trigger premature termination at IPA sites. To map cleavage and polyadenylation sites genome-wide, we performed 3’ mRNA sequencing (3’ mRNA-seq) in 501mel cells treated with Lurbi or PM54, alongside the CDK12/13 inhibitor THZ531 and cisplatin as comparators for elongation inhibition and generic DNA binding/damage agents, respectively (**Supplementary Fig. 3a**). Motif analysis confirmed a strong enrichment for the canonical AATAAA and ATTAAA polyadenylation signals, validating that the detected peaks correspond to genuine cleavage and polyadenylation sites (**Supplementary Fig. 3b**). Both SynEcts extensively remodelled the poly(A) landscape, increasing detected cleavage and polyadenylation peak numbers substantially (**Supplementary Fig. 3c**), with the proportion of intronic peaks rising, while the proportion mapping to annotated TES regions decreased. Differential usage analysis identified thousands of sites induced and suppressed by each compound, with a comparable redistribution upon THZ531 treatment (**Supplementary Fig. 3d**). By contrast, cisplatin used at an equitoxic dose altered only 179 sites in total (**Supplementary Fig. 3d**), suggesting that this remodelling is not a generic consequence of covalent DNA binding or damage. Peaks induced by Lurbi and PM54 were overwhelmingly intronic, whereas suppressed peaks were predominantly located at annotated TES regions (**Fig. 3a**), with THZ531 mimicking this signature (**Supplementary Fig. 3e**). Both SynEcts therefore redirect 3’-end processing away from canonical termination sites and toward gene body IPA sites, phenocopying CDK12/13 inhibition.

**Fig. 3.**
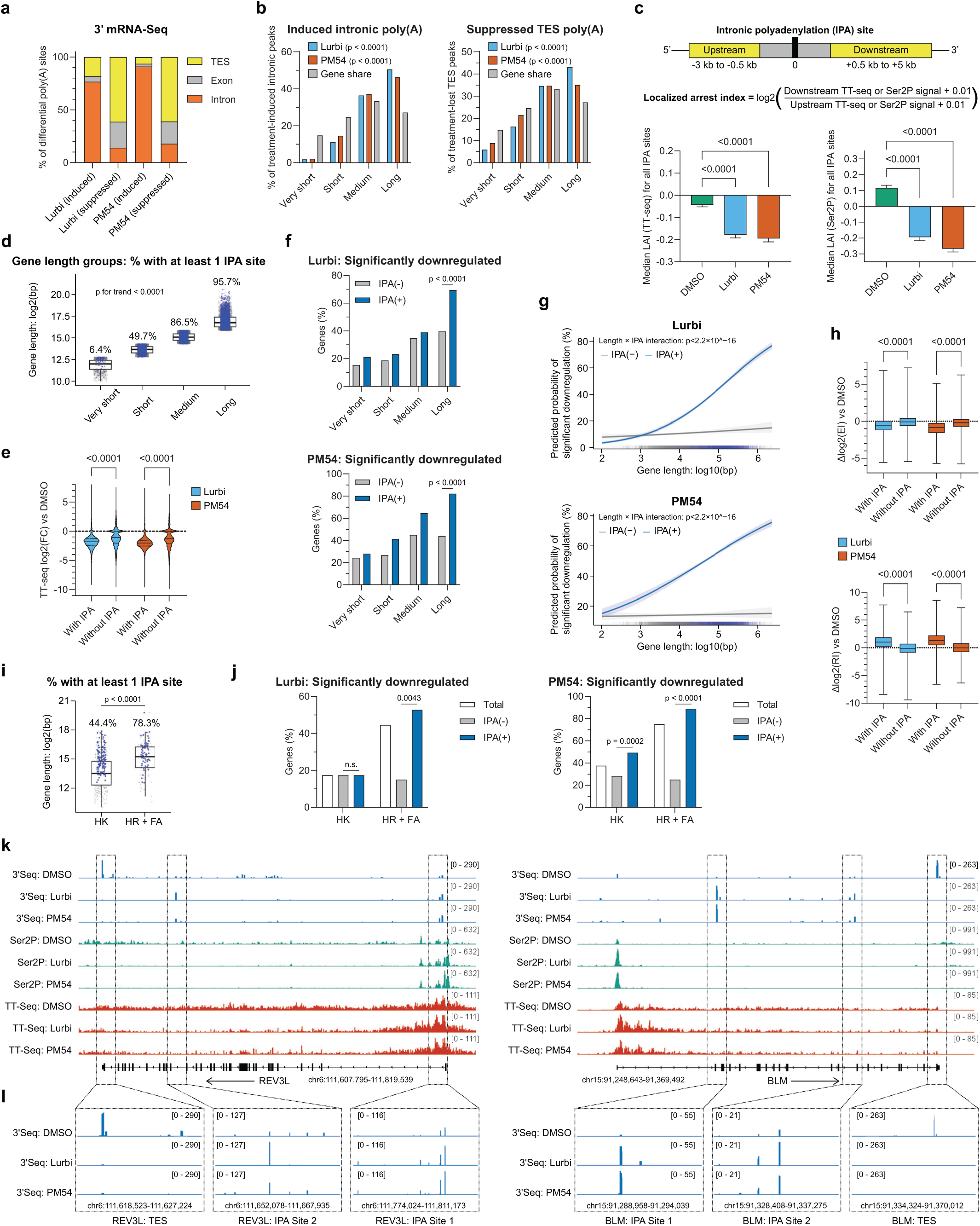
Ecteinascidins trigger premature intronic polyadenylation that preferentially represses long HR and FA genes. 501mel cells were treated with Lurbi or PM54 at 10×IC_50_ for 8 h for 3’ mRNA sequencing (3’ mRNA-seq), or as in Fig. 1 for TT-seq and Fig. 2 for CUT&Tag (schematic of the experimental design in **Supplementary Fig. 3a**). Each sequencing assay was performed in two biological replicates. Genes and length classes are as defined in Fig. 1 unless stated otherwise. **a**, Location of poly(A) peaks significantly induced or suppressed by Lurbi or PM54 (adjusted *P* < 0.05 and more than twofold change) in either introns, exons or TES. **b**, Distribution of treatment-induced intronic poly(A) (IPA) peaks (left) and of suppressed TES poly(A) peaks (right) across the gene-length classes. Grey bars show the share of genes in each class, and *P* values were calculated by χ^2^ test against this distribution. **c**, Schematic of the localized arrest index (as in Fig. 2i) and its median value at IPA sites, measured from TT-seq (left; 14,713 sites) or Ser2P CUT&Tag (right; 31,985 sites). Error bars show the 95% confidence interval, and *P* values were calculated by Friedman test followed by Wilcoxon signed-rank tests. **d**, Length of genes in each length class, with the percentage of genes harboring at least one IPA site indicated above each group (P for trend, Cochran–Armitage test). Median and interquartile range are displayed. **e**, TT-seq log2(FC) vs DMSO of genes with or without IPA sites, compared by Mann–Whitney test. Lines show the median and interquartile range. **f**, Percentage of significantly downregulated genes among genes with (IPA(+)) or without (IPA(–)) IPA sites in each length class. The *P* value compares IPA(+) and IPA(–) long genes (Fisher’s exact test). **g**, Probability of significant downregulation as a function of gene length for IPA(+) and IPA(–) genes, estimated by logistic regression. Shading shows the 95% confidence interval, and the *P* value refers to the interaction between gene length and IPA status (two-sided Wald test). **h**, Change in elongation index (top) and retention index (bottom) of IPA(+) and IPA(–) genes, compared by Mann–Whitney test. Median and interquartile range are displayed. **i**, Gene length of housekeeping (HK; *n* = 394) and homologous recombination plus Fanconi anemia genes (HR + FA; *n* = 102), with the proportion of IPA(+) genes compared by Fisher’s exact test. Median and interquartile range are displayed. **j**, Percentage of significantly downregulated genes among all, IPA(–) and IPA(+) HK and HR + FA genes. *P* values compare IPA(+) and IPA(–) genes within each set (Fisher’s exact test). **k**,**l**, Genome browser tracks of 3’ mRNA-seq, Ser2P CUT&Tag and TT-seq signal at *REV3L* and *BLM* (**k**), with enlarged views of the TES and of IPA sites (**l**).

The induction of IPA sites following SynEct treatment was strongly length-dependent. Long genes, which represented 27% of expressed genes, accounted for 51% and 46% of all induced IPA peaks and 43% and 35% of all suppressed TES peaks (**Fig. 3b**). THZ531-induced IPA peaks and suppressed TES peaks showed a similar enrichment in long genes (**Supplementary Fig. 3f**). Furthermore, these treatment-induced IPA sites were not evenly distributed along genes, but were concentrated in the 5’ portion of the gene body, with a density peak shortly downstream of the TSS and a progressive decline toward the TES for both SynEcts and THZ531 (**Supplementary Fig. 3g**). To determine whether transcription was actually interrupted at these positions, we calculated the LAI (as defined in **Fig. 2i**) comparing TT-seq and Ser2P CUT&Tag signals immediately downstream and upstream of each IPA site (**Fig. 3c**). In DMSO-treated cells, TT-seq LAI across IPA sites was only slightly negative, reflecting low basal termination at intronic sites, whereas upon Lurbi and PM54 treatment it dropped sharply (**Fig. 3c**, left). For Ser2P CUT&Tag, signal in DMSO-treated cells was higher downstream than upstream of IPA sites, as expected for a modification that accumulates as RNAPII progresses along the gene body. Upon SynEct treatment, however, this polarity was reversed to strongly negative values (**Fig. 3c**, right). Both nascent transcription and elongating RNAPII were therefore depleted downstream of IPA sites in SynEct-treated cells, indicating that premature transcription termination occurs at these intronic sites.

We next asked whether the presence of an IPA site predicted the transcriptional fate of a gene. The proportion of genes carrying at least one IPA site rose steeply with gene length, from 6.4% of very short genes to 95.7% of long genes (**Fig. 3d**). Consistent with this, genes with IPA sites (IPA(+)) were significantly more repressed in TT-seq than genes without IPA sites (IPA(–)) for both SynEcts (**Fig. 3e**). In very short genes however, the presence of an IPA site had little effect, raising the proportion of significantly downregulated genes from 15.5% to 21.3% for Lurbi and from 24.4% to 28.1% for PM54 (**Fig. 3f**). This difference widened substantially in long genes, where 39.6% of IPA(–) versus 69.5% of IPA(+) genes were repressed by Lurbi, and 44.1% versus 82.1% by PM54 (**Fig. 3f**). Modelling the probability of significant downregulation as a function of gene length by logistic regression made this dependence explicit: the probability rose steeply with length for IPA(+) genes but only weakly for IPA(–) genes, with a highly significant length × IPA interaction for both compounds (**Fig. 3g**). Consistently, IPA(+) genes displayed a significantly greater reduction in TT-seq elongation index (Δlog2(EI)) and a stronger increase in RNAPII retention index (Δlog2(RI)) than IPA(–) genes upon treatment with either drug (**Fig. 3h**). Gene length and intronic polyadenylation therefore do not act independently, but compound one another: length alone had a limited effect in the absence of IPA sites, IPA sites alone had little effect in short genes, and SynEct-induced repression was greatest where the two coincided.

Being longer than HK genes, HR and FA genes were correspondingly more prone to intronic polyadenylation: 78.3% carried at least one IPA site against 44.4% of HK genes (**Fig. 3i**). Whereas the presence of an IPA site had only a limited effect on the repression of HK genes by SynEcts, a substantially larger proportion of IPA(+) than IPA(–) HR and FA genes were downregulated (**Fig. 3j**). The preferential loss of HR and FA transcripts therefore follows from two architectural properties of this gene class, their length and their IPA site content. This was evident at individual DNA repair genes such as *REV3L* and *BLM*, where Lurbi and PM54 strongly increased 3’ mRNA-seq signal at IPA sites while poly(A) signal at the canonical TES nearly disappeared, accompanied by a loss of downstream Ser2P and TT-seq signals (**Fig. 3k,l**). By contrast, no such changes occurred at the short, IPA-devoid HK gene *GAPDH* (**Supplementary Fig. 3h**). To confirm these effects over time, we measured transcript levels by RT-qPCR using primer pairs located upstream (pre-IPA) and downstream (post-IPA) of identified IPA sites. In *ATM*, *ATR*, *BLM* and *BRCA2*, pre-IPA amplicons declined only modestly over 12 h of SynEct treatment, whereas post-IPA amplicons were progressively and almost completely lost (**Supplementary Fig. 3i**). THZ531 produced the same divergence, whereas cisplatin affected neither amplicon and instead slightly increased *BLM* and *BRCA2* transcript levels (**Supplementary Fig. 3i**). In HK genes devoid of significant IPA sites (*ACTB*, *GAPDH* and *RPL13A*), amplicons positioned at early and late regions of the gene body behaved identically and were unaffected by any of the four compounds (**Supplementary Fig. 3j**). We also measured *ATM* transcript levels across four exons. Exon 2 (pre-IPA) was largely unchanged by SynEcts and THZ531, whereas exons 3, 15 and 21 (post-IPA) were significantly reduced by all three compounds (**Supplementary Fig. 3k**).

Taken together, these data identify premature cleavage and polyadenylation at intronic sites as the mechanism by which the SynEct-induced processivity defect is converted into a loss of full-length transcripts, and show that the fate of a gene upon SynEct treatment depends jointly on its length and on its IPA site content.

### Synthetic ecteinascidins induce pan-cancer BRCAness and HR deficiency by depleting long DNA repair factors and elongation regulators

Because gene length and IPA density are architectural features of the genome rather than lineage-specific programs, we expected elongation failure to silence HR and FA genes across cancer types. Disruption of transcription elongation, such as through loss of CDK12/13 or BRD4, has been shown to induce BRCAness (Lord and Ashworth, 2016; Dubbury et al., 2018; Sun et al., 2018; Krajewska et al., 2019; Quereda et al., 2019). To test whether SynEcts act as general inducers of BRCAness across cancer lineages, we performed bulk RNA-seq after 8 h of Lurbi or PM54 treatment (10×IC50) in five HR-proficient lines of different tissue origins: 501mel (melanoma), DMS53 (small-cell lung), A549 (non-small-cell lung), MCF7 (breast) and SKOV3 (ovarian) (**Supplementary Fig. 4a**). Both SynEcts induced extensive transcriptional reprogramming across all five models, deregulating several thousand genes per cell line (**Supplementary Fig. 4b,c** and **Supplementary Table 4**). While the identity of the deregulated genes varied across tissues, consistent with cell-type-specific oncogene addiction, the physical rule governing transcriptional repression was invariant across all five lineages. When genes were stratified into length deciles, median expression decreased progressively with increasing length in every model (**Supplementary Fig. 4d**). Consistently, genes significantly downregulated by SynEcts had substantially longer median gene spans than all expressed genes, whereas upregulated genes were significantly shorter in all five models (**Supplementary Fig. 4e**). Furthermore, RT-qPCR time courses across IPA sites in ovarian SKOV3 cells reproduced the selective loss of post-IPA amplicons in key HR genes upon treatment with Lurbi, PM54 or THZ531, whereas cisplatin had no effect and IPA-devoid housekeeping genes were unaltered (**Supplementary Fig. 4f,g**).

We next asked whether this shared length dependency converged on a conserved core of target genes across all five cancer models. Intersection of the downregulated gene sets identified 740 genes repressed by Lurbi and 511 by PM54 in all five cell lines, of which 449 genes were shared by both compounds (**Fig. 4a** and **Supplementary Table 4**). Pathway and Gene Ontology analysis of this pan-cancer core revealed the significant enrichment of the two main functional categories identified earlier: HR and FA repair pathways, and regulation of RNAPII-mediated transcription (**Fig. 4b**). Inspection of individual core targets confirmed the consistent repression of canonical HR and FA effectors (including BARD1, BLM, BRCA1, BRCA2, BRIP1, FANCM, and REV3L) alongside key transcriptional regulators (including AFF1, BRD4, CDK8, CDK12, CDK13, CDK19, and EP300), all of which span more than 60 kb (**Fig. 4c**). Double-strand break repair (DSBR) and interstrand crosslink repair (ICLR), specifically HR and FA, were enriched among downregulated genes in every line and treatment, alongside RNAPII transcription regulation (**Fig. 4d** and **Supplementary Fig. 5a**). By contrast, repair pathways dominated by shorter genes, including single-strand break repair (SSBR), were largely spared (**Fig. 4d**). Across the five models, 45–65% of HR and FA genes were significantly downregulated, compared with fewer than 25% of HK genes, a substantial fraction of which were instead upregulated (**Fig. 4e**). Gene set enrichment analysis (GSEA) confirmed this opposition, with HR and FA genes showing strong negative enrichment while HK genes were positively enriched (**Supplementary Fig. 5b,c**). Interrogation of curated BRCAness and PARP inhibitor sensitivity signatures (**Supplementary Table 3**) likewise demonstrated a strong repression across all models (**Supplementary Fig. 5b–e**). RT-qPCR assays independently confirmed the cancer-spanning downregulation of HR, FA, BRCAness and transcriptional regulator mRNAs after Lurbi or PM54 treatment (**Supplementary Fig. 5f**).

**Fig. 4.**
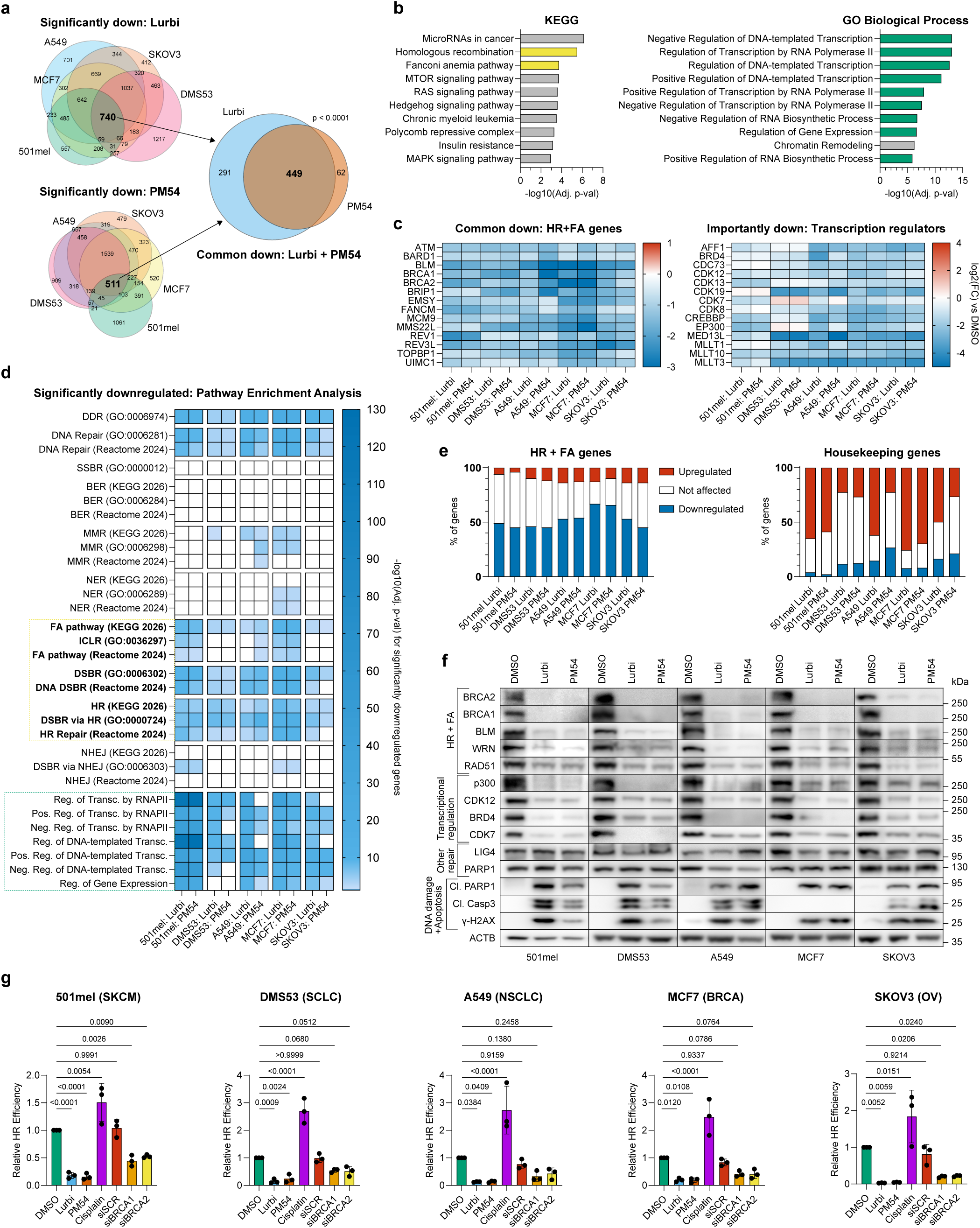
Ecteinascidins induce a BRCAness state and HR deficiency in HR-proficient cancer cells. **a**, Left: Venn diagrams of the genes significantly downregulated by 8 h treatments with 10×IC_50_ of Lurbi or PM54 in 5 different cancer cell lines (adjusted P < 0.001 and |log2(FC)| > 0.415 relative to DMSO; schematic of the experimental design in **Supplementary Fig. 4a**). Right: Overlap of the two five-line core sets (740 and 511 genes), 449 of which are shared. Hypergeometric test P-value is indicated. **b**, KEGG pathways and GO biological processes enriched among the 449 genes downregulated by both drugs in all five lines. Pathways involved in regulation of transcription (green) and DNA damage response and repair (yellow) are highlighted. **c**, Heatmaps of the change in expression (log2(FC)) of commonly downregulated HR + FA genes (left) and of selected transcriptional regulators (right). **d**, Enrichment of DNA repair and transcription-related gene sets (GO, KEGG 2026 and Reactome 2024) among the significantly downregulated genes in each condition; blue cells display −log10(adjusted P-values), white cells are not significant. Gene sets involved in regulation of transcription (green) and HR + FA pathways (yellow) are highlighted. DDR, DNA damage response; SSBR, single-strand break repair; BER, base excision repair; MMR, mismatch repair; NER, nucleotide excision repair; ICLR, interstrand crosslink repair; DSBR, double-strand break repair; NHEJ, non-homologous end joining. **e**, Percentage of HR + FA genes and of housekeeping genes (**Supplementary Table 3**) that are significantly upregulated, not affected or significantly downregulated in each condition. **f**, Immunoblots of HR and FA proteins, transcriptional regulators, other DNA repair proteins and markers of DNA damage and apoptosis after treatment with Lurbi or PM54 (20 h at 5× IC_50_). β-Actin served as a loading control, and the blots are representative of three biological replicates. **g**, HR efficiency measured after 12 h of 5×IC_50_ treatments with Lurbi, PM54 or cisplatin (Cispla), or after 72 h of siRNA-mediated depletion of BRCA1 or BRCA2 (siSCR, non-targeting control). Values are relative to DMSO and shown as mean ± s.d. of three biological replicates. *P* values were calculated by one-way ANOVA with Dunnett’s multiple-comparisons test against DMSO.

We next verified whether this transcriptional reprogramming translated to the protein and functional levels. Immunoblotting after 20 h of treatment revealed a marked, pan-cancer depletion of the HR and FA proteins BRCA1, BRCA2, BLM, WRN and RAD51, as well as the transcriptional regulators EP300 (p300), CDK12, BRD4 and CDK7 (**Fig. 4f**). By contrast, protein levels of the NHEJ factor LIG4 and the SSBR enzyme PARP1 remained stable, while cleaved PARP1, cleaved caspase-3 and γ-H2AX accumulated (**Fig. 4f**). Furthermore, evaluating clinical transcriptional signatures of functional HRD (**Supplementary Table 3**) revealed that SynEcts downregulated genes typically lost in HRD tumors while upregulating HRD-induced genes (**Supplementary Fig. 5g-i**), resulting in a significant increase in composite transcriptional HRD scores across the five models (**Supplementary Fig. 5h**). Functionally, plasmid-based reporter assays demonstrated that both Lurbi and PM54 severely impaired HR repair efficiency in all five cancer models, matching or exceeding the reduction achieved by siRNA-mediated depletion of BRCA1 or BRCA2 (**Fig. 4g** and **Supplementary Fig. 5j**). To test whether HRD induction was specific rather than a consequence of DNA damage, we treated all five lines with equitoxic cisplatin. Unlike SynEcts, cisplatin did not repress HR, FA or transcriptional regulator genes by RT-qPCR (**Supplementary Fig. 5f**) or immunoblotting (**Supplementary Fig. 5k**). Instead, cisplatin increased protein levels of BRCA1, BRCA2, BLM, RAD51 and CDK12 (**Supplementary Fig. 5k**) and significantly stimulated HR activity in all five models (**Fig. 4g**).

Notably, the pan-cancer core of SynEct-repressed genes encompassed not only HR and FA effectors, but also the elongation regulators that reportedly control their expression, including *BRD4* or *CDK12/13* (**Fig. 4c,f**), themselves being long and IPA-rich genes (Sun et al., 2018; Krajewska et al., 2019; Veo et al., 2021). We therefore asked whether these regulators were lost early enough to potentially compound the repression of long repair genes. Nascent transcription of key elongation regulators and HR/FA genes declined simultaneously and to a similar extent (**Supplementary Fig. 6a**). At the level of steady-state mRNA, however, the two groups diverged markedly. RT-qPCR time courses showed that BRD4, CDK7, CDK12 and CDK13 transcripts decayed substantially faster than ATM, BRCA1, BRCA2 and BLM transcripts over 12 h of treatment (**Supplementary Fig. 6b,c**). Immunoblot time courses confirmed the hierarchy at protein level: CDK12, BRD4 and CDK7 fell by 2 to 4 h, with a parallel loss of Ser2P and unchanged total RNAPII, whereas BRCA1, BRCA2, ATM, BLM and RAD51 declined only between 8 and 12 h, followed by cleaved caspase-3 and γ-H2AX (**Supplementary Fig. 6d**). Since nascent synthesis of both groups fell together, this lag likely reflects the previously described short mRNA and protein half-lives of transcriptional regulators (Schwanhäusser et al., 2011; Tani et al., 2012; Mathieson et al., 2018). To verify that their loss is sufficient to drive HR and FA repression in our models, we depleted BRD4, CDK7, CDK9 and CDK12 individually by siRNA in 501mel, DMS53 and SKOV3 cells. Their knockdown strongly reduced the mRNA and protein levels of HR and FA genes across all three cell lines, with CDK9 depletion having a more modest effect, whereas shorter repair genes were largely spared (**Supplementary Fig. 6e,f**). Finally, we benchmarked SynEcts against inhibitors of distinct steps of the transcription cycle: triptolide (TPL; TFIIH/XPB initiation inhibitor; Titov et al., 2011), NVP-2 (CDK9 pause-release inhibitor; Olson et al., 2018) and THZ531 (CDK12/13 elongation inhibitor; Zhang et al., 2016), alongside cisplatin (**Supplementary Fig. 6g**). THZ531 shared the most deregulated genes with SynEcts (**Supplementary Fig. 6h**), with their common downregulated genes enriched for FA and HR repair (**Supplementary Fig. 6i**). Comparing the magnitude of HR and FA gene repression across all treatments confirmed that Lurbi, PM54 and THZ531 induced the strongest downregulation, whereas TPL and NVP-2 had moderate effects and cisplatin caused no repression (**Supplementary Fig. 6j**).

Taken together, these results suggest that SynEcts induce a conserved pan-cancer BRCAness state, driven by a self-reinforcing, two-tiered mechanism: primary length- and IPA-dependent premature termination directly truncates long HR, FA and transcriptional regulator transcripts, while a secondary mechanism, the rapid loss of short-lived elongation regulators such as CDK12/13 and BRD4, potentially exacerbates the elongation defect, locking cancer cells into a HR-deficient state.

### Sublethal doses of synthetic ecteinascidins induce synthetic lethality with DDR inhibitors and overcome PARP inhibitor resistance

We next asked whether this functional HRD sensitizes HR-proficient cells to PARP inhibition. To test whether a BRCAness state emerges even at sublethal drug exposures, we treated 501mel, A549, MCF7 and SKOV3 cells for 72 h with Lurbi or PM54 at half of respective IC50 values (**Supplementary Table 1**), alone or in combination with the PARP inhibitor olaparib. At these sublethal doses, both SynEcts markedly reduced the mRNA levels of HR and FA genes as well as transcriptional regulators, while housekeeping transcripts remained relatively unchanged (**Fig. 5a**). Olaparib alone had no effect on the expression of these genes. Immunoblotting confirmed that sublethal SynEct treatment depleted BRCA1 and BRCA2 proteins across all four models (**Fig. 5b**). Notably, whereas cleaved PARP1, cleaved caspase-3 and γ-H2AX remained near basal levels following single-agent treatment with either SynEcts or olaparib, combining sublethal Lurbi or PM54 with olaparib triggered a robust induction in every cell line (**Fig. 5b**). We next assessed cell viability across 72-h dose matrices combining increasing concentrations of Lurbi or PM54 with olaparib and quantified drug interactions using the Highest Single Agent (HSA) model. Combining either SynEct with olaparib produced strong and reproducible synergy across all four HR-proficient models, yielding peak HSA scores reaching 21.0 to 44.5 for Lurbi and 26.8 to 49.9 for PM54 (**Fig. 5c**). By contrast, combining cisplatin with olaparib resulted in largely additive effects (**Supplementary Fig. 7a**). Inspection of the growth inhibition matrices confirmed that sublethal concentrations of Lurbi or PM54 strongly sensitized cells to olaparib at doses where single agents had minimal activity, an effect not achieved with cisplatin (**Supplementary Fig. 7b–d**). To independently validate these interactions, we performed combination dose-response analyses and calculated Chou-Talalay Combination Index (CI) and Dose Reduction Index (DRI) values (Chou and Talalay, 1984; Chou, 2006, 2010). Both Lurbi and PM54 exhibited potent synergy with olaparib across all four cell lines (**Fig. 5d** and **Supplementary Fig. 7f**), with DRI values indicating substantial dose-reduction potential (**Supplementary Fig. 7g**). Conversely, cisplatin-olaparib combinations displayed a lack of synergy and minimal dose-reduction benefit (**Supplementary Fig. 7e–g**). Combination assays at the optimal synergistic concentrations showed that adding olaparib to SynEcts significantly reduced cell viability (**Fig. 5e**) and strongly increased apoptosis relative to single agents across all four models (**Fig. 5f**), whereas adding olaparib to cisplatin did neither (**Fig. 5e,f**). To determine whether SynEct-induced BRCAness sensitizes cancer cells to other PARP inhibitors, we next tested combinations with the potent PARP-trapping agent talazoparib (Murai et al., 2014). Both Lurbi and PM54 synergized with talazoparib in SKOV3 cells (**Supplementary Fig. 7h**). Furthermore, because HR-deficient cells experience elevated replication stress and rely on ATR- and ATM-mediated checkpoint signaling (Johnson et al., 2016; Yazinski et al., 2017; Pilié et al., 2019; Mak et al., 2020), we evaluated combinations with the ATR inhibitor berzosertib and the ATM inhibitor KU-55933, both of which yielded pronounced synergy (**Supplementary Fig. 7i,j**).

**Fig. 5.**
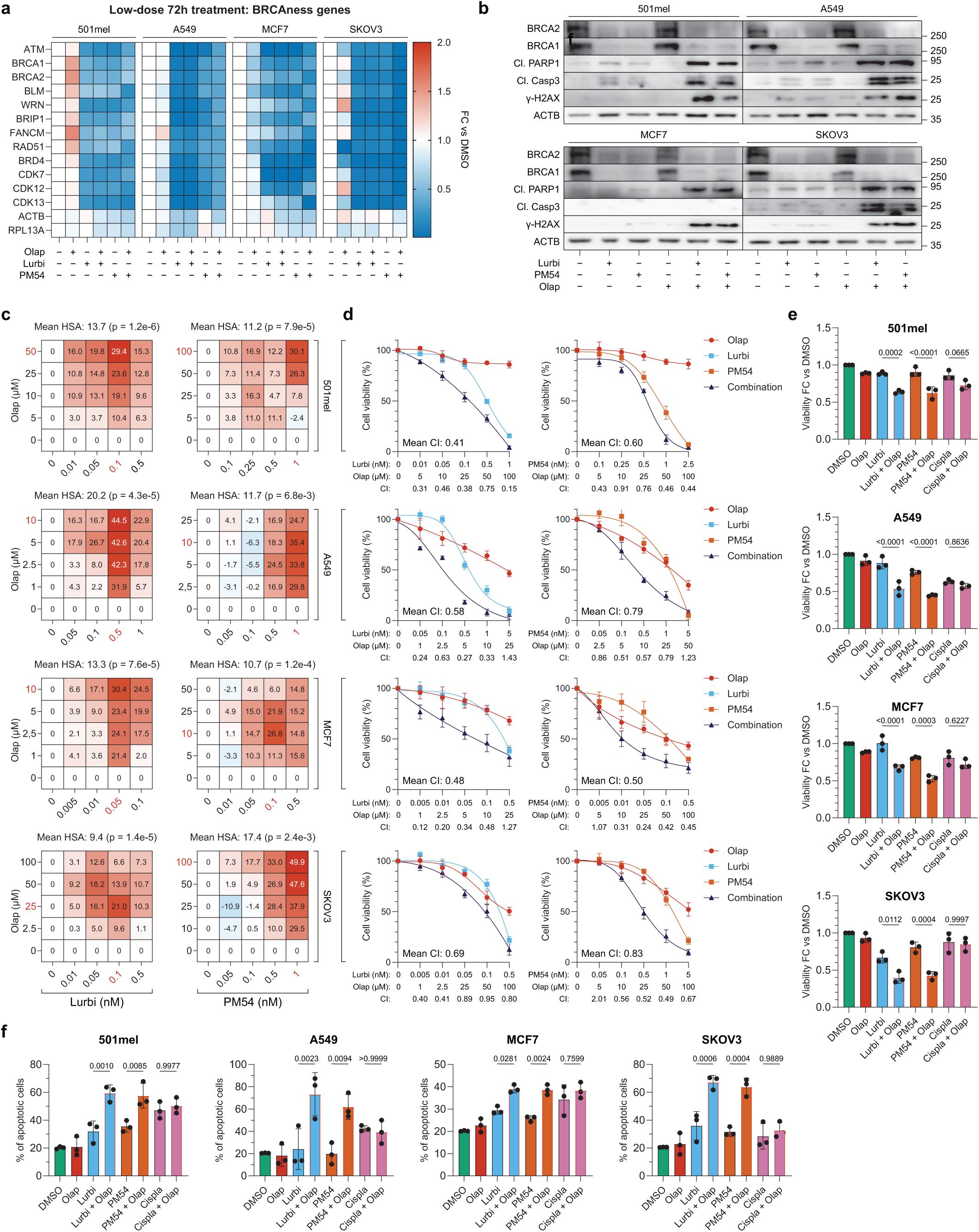
Sublethal doses of ecteinascidins synergize with PARP inhibition in HR-proficient cancer cells. 501mel, A549, MCF7 and SKOV3 cells were treated for 72 h with Lurbi or PM54 at 0.5×IC_50_ and with olaparib (Olap) at 5 µM or at indicated concentrations, alone or in combination. **a**, Heatmap of the expression of HR and FA genes, transcriptional regulators and HK genes measured by RT-qPCR, shown as mean fold change relative to DMSO (three biological replicates). **b**, Immunoblots of BRCA1, BRCA2, cleaved PARP1, cleaved caspase-3 and γ-H2AX after the treatments in **a**. β-Actin served as a loading control, and the blots are representative of three biological replicates. **c**, Heatmaps showing synergy scores calculated using the Highest Single Agent (HSA) model for different combinations of Lurbi or PM54 with Olap, averaged over three biological replicates. HSA scores above 10 indicate synergy, scores between –10 and 10 an additive effect and scores below –10 antagonism. Each matrix displays the mean HSA score across all 16 dose combinations and its P value (two-sided one-sample t-test against zero). Doses marked in red are those producing the highest synergy scores and used for subsequent single-dose combination assays. **d**, Dose–response cell viability curves for Olap, Lurbi or PM54 alone and in combination at the indicated doses, shown as mean ± s.d. of three biological replicates. Combination index (CI) values were calculated with the Chou–Talalay method; values below 1 indicate synergy, values of 1 an additive effect and values above 1 antagonism. **e**, Cell viability measured by crystal violet staining, relative to DMSO, after treatment with Lurbi, PM54 or Cispla alone or with Olap. Respective drug concentrations corresponded to those found to produce the highest synergy scores in **c** and **Supplementary Fig. 7a**. **f**, Percentage of apoptotic (annexin V-positive) cells after the treatments in **e**. In **e** and **f**, data are mean ± s.d. of three biological replicates, and *P* values comparing each combination against the respective single-agent treatment were calculated by one-way ANOVA with Tukey’s multiple-comparisons test.

In the clinic, the efficacy of PARP inhibitors in BRCA1/2-mutant cancers is frequently limited by intrinsic or acquired resistance, which most commonly arises through the restoration of homologous recombination via secondary reversion mutations or stabilization of hypomorphic BRCA1 isoforms (Johnson et al., 2013; Noordermeer and van Attikum, 2019; Dias et al., 2021). Because SynEcts act upstream by impairing transcriptional elongation across multiple HR and FA genes simultaneously, we hypothesized that they would collapse HR capacity even in cells that have acquired PARPi resistance through HR restoration. To test this, we employed two BRCA1-mutant triple-negative breast cancer models: HCC1937 cells, which exhibit intrinsic resistance to olaparib (Johnson et al., 2016; Zhu et al., 2021) (IC50 > 50 µM), and an acquired olaparib-resistant derivative of MDA-MB-436 cells (Olap-R), which displayed a 14.7-fold increase in olaparib IC50 compared to parental (WT) cells (**Supplementary Fig. 8a**). Despite their marked resistance to olaparib, both HCC1937 and Olap-R cells remained sensitive to low nanomolar concentrations of Lurbi and PM54 (**Supplementary Fig. 8a**). Bulk RNA-seq and RT-qPCR analyses revealed that SynEcts strongly repressed HR and FA genes as well as transcriptional regulators in HCC1937 and Olap-R cells (**Supplementary Fig. 8b,c**). Immunoblotting confirmed the depletion of BRCA1, BRCA2, BLM, RAD51, CDK12, BRD4 and CDK7 proteins in both models, and the induction of cleaved caspase-3 and γ-H2AX (**Supplementary Fig. 8d**). Functionally, HR assays demonstrated that acquired olaparib resistance in Olap-R cells was accompanied by a 3-fold increase in basal HR efficiency compared to parental WT cells (**Supplementary Fig. 8e**, right), confirming functional HR restoration. Strikingly, treatment with SynEcts completely abolished HR activity in HCC1937, parental MDA-MB-436 WT and Olap-R cells, whereas cisplatin significantly increased HR efficiency in all three lines (**Supplementary Fig. 8e**). Consistent with this suppression of restored HR, sublethal concentrations of SynEcts induced robust synergy with olaparib in HCC1937 and Olap-R cells (**Supplementary Fig. 8f,g**). In both resistant models the combination reduced viability, increased apoptosis and raised nuclear γ-H2AX above either single agent (**Supplementary Fig. 8h–j**).

In conclusion, sublethal doses of SynEcts induce a functional BRCAness state that drives synthetic lethality with PARP, ATR and ATM inhibitors in innately HR-proficient cancers, and overcomes both intrinsic and acquired PARPi resistance by extinguishing reactivated HR repair.

### PARP inhibition amplifies XPF-dependent DNA breaks at drug binding sites in active chromatin

Unlike pure transcriptional inhibitors, SynEcts are covalent DNA-binding agents that themselves induce DNA DSBs (Soares et al., 2007; Feuerhahn et al., 2011; Santamaría Nuñez et al., 2016). Because SynEcts also suppress HR and FA repair, we hypothesized that combining them with PARP inhibitors would lead to a toxic accumulation of unrepaired DSBs by simultaneously generating DNA lesions and disabling the pathways required for their resolution. To test this, we assessed DNA damage by γ-H2AX immunofluorescence following 72 h of treatment with SynEcts and olaparib at sublethal concentrations. Across all four cancer models, combination treatment resulted in a marked increase in nuclear γ-H2AX signal compared to either agent alone (**Fig. 6a,b**). The combination of cisplatin and olaparib, in contrast, showed minimal or no increase in γ-H2AX levels compared to single-agent treatments (**Fig. 6c**). Consistently, comet assays revealed a substantial increase in DSBs following SynEct-olaparib co-treatment, whereas the cisplatin-olaparib combination failed to increase DNA damage above cisplatin monotherapy (**Fig. 6d,e**).

**Fig. 6.**
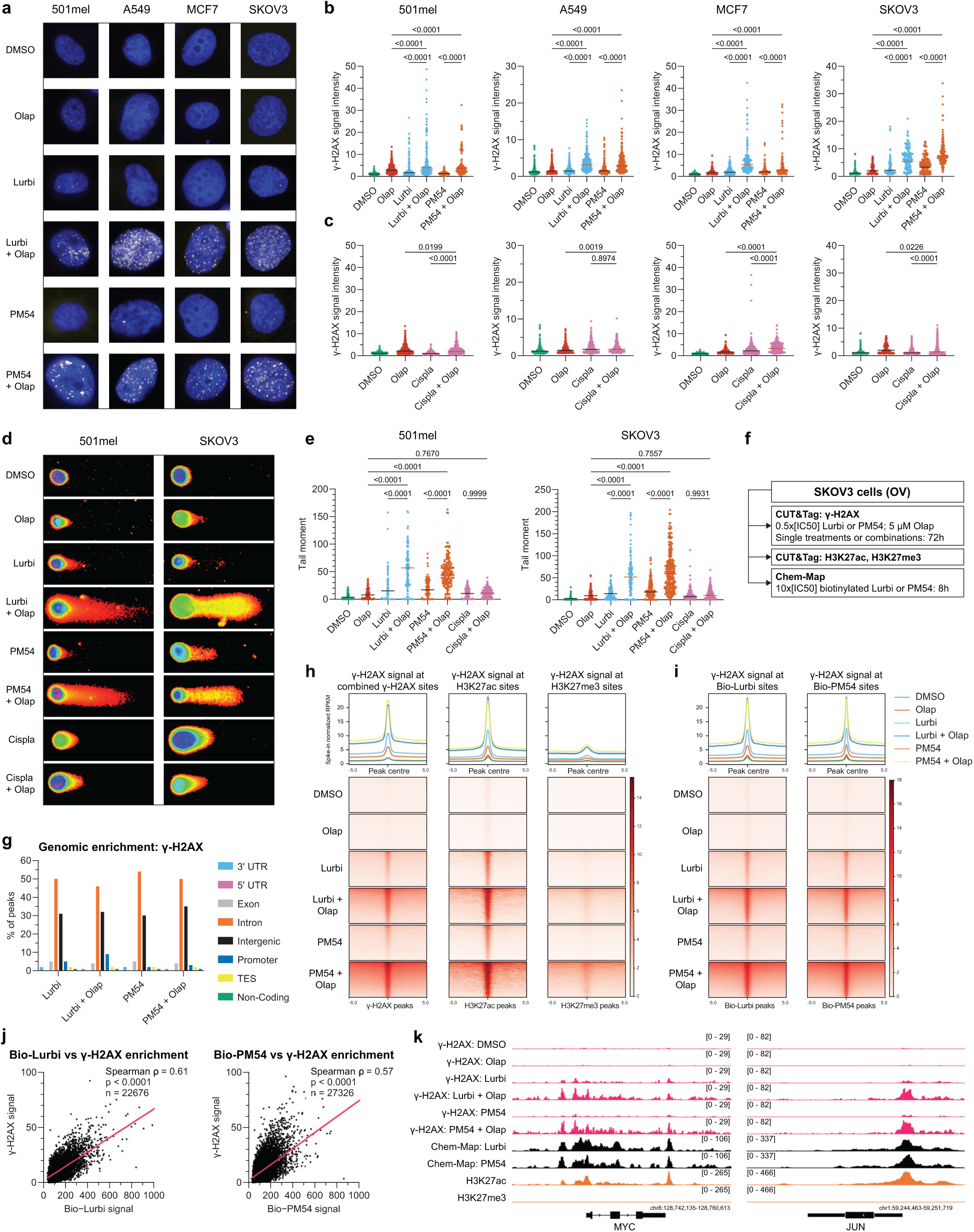
Ecteinascidin–olaparib combinations increase DNA damage at actively transcribed chromatin. Cells were treated for 72 h with Lurbi, PM54, Olap or Cispla, alone or in combination. Respective drug concentrations corresponded to those found to produce the highest synergy scores in Fig. 5c and **Supplementary Fig. 7a**, unless stated otherwise. **a**, Representative immunofluorescence images of γ-H2AX (white) and DAPI (blue) in single nuclei of 501mel, A549, MCF7 and SKOV3 cells. **b**,**c**, Quantification of γ-H2AX signal per nucleus, relative to DMSO, after treatment with Lurbi or PM54 (**b**) or Cispla (**c**), with or without Olap. **d**,**e**, Representative images of neutral comet assays (**d**) and quantification of comet tail moments (**e**) in 501mel and SKOV3 cells. In **b**, **c** and **e**, each dot represents one nucleus (131–539 per condition) or comet (129–283 per condition) pooled from three biological replicates, and lines show the median. *P* values were calculated by one-way ANOVA with Tukey’s multiple-comparisons test. **f**, Schematic of the experimental design in SKOV3 cells. Spiked-in γ-H2AX CUT&Tag was performed after 72 h of treatment with 0.5×IC_50_ of Lurbi and PM54 and/or 5 µM Olap, H3K27ac and H3K27me3 CUT&Tag in DMSO-treated cells, and Chem-map as in Fig. 1. The CUT&Tag assays were performed in two biological replicates and Chem-map in three. **g**, Distribution of γ-H2AX peaks across genomic features after each treatment. **h**,**i**, Average metagene profiles (top) and heatmaps (bottom) of spike-in-normalized γ-H2AX signal centered on combined γ-H2AX peaks and on H3K27ac and H3K27me3 peaks (**h**), or on Bio-Lurbi and Bio-PM54 binding sites (**i**). **j**, Chem-map signal plotted against spike-in-normalized γ-H2AX signal in Lurbi + Olap-treated (left; *n* = 22,676 Bio-Lurbi peaks) or PM54 + Olap-treated (right; *n* = 27,326 Bio-PM54 peaks) SKOV3 cells at drug-binding sites within protein-coding genes, with linear fit and two-sided Spearman correlation indicated. **k**, Genome browser tracks of γ-H2AX signal for each treatment, Chem-map, H3K27ac and H3K27me3 at the *MYC* and *JUN* genes.

To determine the genomic localization of this damage, we performed spike-in-normalized γ-H2AX CUT&Tag in SKOV3 cells, together with H3K27ac and H3K27me3 CUT&Tag and Chem-map of Bio-Lurbi and Bio-PM54 (**Fig. 6f**). Combination treatment did not alter the global genomic distribution of γ-H2AX peaks, with 60–70% mapping to genic regions, predominantly within introns (**Fig. 6g**). However, co-treatment with olaparib and either SynEct strongly increased γ-H2AX signal intensity across combined γ-H2AX peaks compared to single-agent treatments (**Fig. 6h**). Because SynEcts preferentially bind open chromatin at actively transcribed genes, we examined whether this damage localized to active or repressive chromatin states. γ-H2AX signal was strongly enriched at H3K27ac-marked chromatin but was absent from repressive H3K27me3-marked regions (**Fig. 6h**). Consistently, γ-H2AX was highly enriched directly at Bio-Lurbi and Bio-PM54 binding sites (**Fig. 6i**), and γ-H2AX signal intensity correlated closely with Chem-map drug-binding signal across intragenic binding sites (**Fig. 6j**), indicating that the combination with olaparib amplifies the persistence of DNA lesions at drug-bound loci rather than inducing new damage sites. This convergence was particularly prominent at highly expressed and strongly drug-bound oncogenes such as *MYC* and *JUN*, where amplified γ-H2AX peaks, SynEct binding and H3K27ac coincided (**Fig. 6k**).

Ecteinascidins do not cleave DNA directly; instead, the breaks they induce are generated when the NER machinery engages the drug and the structure-specific endonuclease XPF-ERCC1 incises surrounding DNA (Feuerhahn et al., 2011; Son et al., 2024). We asked whether the same mechanism operates here, and whether removing XPF would abolish the synergy with olaparib. We therefore generated an XPF-knockout A549 line (KO-XPF) by CRISPR-Cas9 alongside a non-targeting control line (KO-NT) (**Supplementary Fig. 9a**). SynEct treatment induced significantly less γ-H2AX in KO-XPF cells than in control cells (**Supplementary Fig. 9b**), showing that break formation by SynEcts requires XPF. Interestingly, XPF loss had little effect on IC50 values (**Supplementary Fig. 9c**), suggesting that at low doses the transcriptional effects of SynEcts are more detrimental than their DNA damage effects. Indeed, the transcriptional arm of drug action was intact in KO-XPF cells: BRCA1 and BRCA2 were downregulated by both compounds as in control cells (**Supplementary Fig. 9d**), and HR efficiency, which XPF loss did not affect on its own, was suppressed to the same extent (**Supplementary Fig. 9e**). The DNA damage arm, in contrast, was lost. Immunoblotting showed that in control cells SynEct monotherapy induced low levels of cleaved PARP1 and γ-H2AX while the combination with olaparib increased both strongly, whereas in KO-XPF cells the combination induced no more than the monotherapies (**Supplementary Fig. 9f**). Synergy was lost accordingly: HSA analysis returned synergistic interactions in control cells (mean HSA scores of 11.5 and 10.9) but only additive effects in KO-XPF cells (mean HSA scores of 1.9 and –2.1; **Supplementary Fig. 9g**), and combination treatment no longer increased the fraction of apoptotic cells over monotherapy (**Supplementary Fig. 9h**).

In summary, these findings show that SynEcts induce XPF-dependent DNA breaks at actively transcribed genomic regions corresponding to their chromatin-binding sites, and that PARP inhibition amplifies this damage at the same loci rather than creating new lesions. Furthermore, XPF loss decouples the two activities of SynEcts: XPF is dispensable for transcriptional repression but is strictly required for drug-induced DNA break formation. Thus, SynEcts simultaneously inflict XPF-dependent DNA damage at active chromatin and transcriptionally silence the HR and FA pathways that would normally repair it, leading to synthetic lethality with PARP inhibitors.

## Discussion

The pharmacological induction of HRD represents an attractive strategy to expand the clinical reach of PARPi beyond tumors harboring *BRCA1/2* mutations (Lord and Ashworth, 2016; Abbotts et al., 2022). Despite extensive preclinical efforts, however, no pharmacological agent capable of reliably inducing HRD and sensitizing HR-proficient cancers to PARPi has yet achieved clinical approval for this indication. Here, we identify synthetic ecteinascidins (SynEcts), including the clinically approved drug lurbinectedin and its clinical-stage analog PM54, as DNA-binding bona fide inhibitors of productive transcription elongation that induce a BRCAness state across diverse cancer lineages. Mechanistically, we demonstrate that SynEct-induced transcriptional repression scales with gene length and IPA site content, resulting in the preferential suppression of long genes involved in transcription regulation and in the HR and FA repair pathways. This transcriptional vulnerability translates into functional HRD and pronounced sensitization to PARPi, uncovering an actionable therapeutic strategy using agents that are in clinical use or evaluation. Furthermore, these findings establish SynEcts as the first selective elongation-impairing agents of their kind to reach the clinic.

SynEcts also differ fundamentally in their mode of action from previously described transcription elongation inhibitors. Whereas most of them interfere with the activity of transcriptional kinases, including CDK12/13, or co-activators such as BRD4 (Sun et al., 2018; Johnson et al., 2016; Quereda et al., 2019; Gui et al., 2025), SynEcts covalently bind DNA, providing a distinct route to disrupt elongation without directly targeting a single regulatory protein. Previous studies reported that ecteinascidin-DNA adducts can stall transcription-engaged RNAPII and promote its degradation (Feuerhahn et al., 2011; Santamaría Nuñez et al., 2016; Costanzo et al., 2022). Our findings extend these observations by identifying genome-wide determinants of transcriptional sensitivity. Although SynEcts preferentially bind accessible, GC-rich promoters, promoter occupancy poorly predicts the magnitude of transcriptional repression. Instead, TT-seq and RNAPII profiling reveal a relative accumulation of RNAPII and nascent transcription near transcription start sites, accompanied by their progressive depletion across gene bodies, particularly in long genes. Notably, elongating RNAPII locally accumulates at intragenic drug-binding sites without an immediate drop in downstream nascent transcription, indicating that individual SynEct adducts act as kinetic impediments that slow polymerase progression rather than absolute roadblocks that terminate transcription at the lesion itself.

Importantly, gene length alone does not fully explain this selectivity. 3’ mRNA sequencing analyses reveal that SynEcts trigger the extensive redistribution of polyadenylation signals away from canonical TES regions towards cryptic IPA sites, preferentially affecting long genes. As such, genes harboring IPA sites exhibit stronger repression and greater alterations in RNAPII distribution, with a significant interaction between gene length and IPA status. This phenotype closely mirrors the premature cleavage and polyadenylation induced by CDK12/13 inhibition (Dubbury et al., 2018; Krajewska et al., 2019; Quereda et al., 2019). Our findings extend this paradigm to covalent DNA-binding drugs, supporting a model in which slowed RNAPII progression across long, intron-rich genes increases the window of opportunity for the cleavage and polyadenylation machinery to utilize cryptic IPA signals before the polymerase can reach the canonical TES. This architectural rule explains why short, IPA-poor housekeeping genes maintain full-length transcription despite strong promoter drug binding, whereas long, IPA-rich genes undergo profound repression.

Because gene length and IPA density are hardwired features of the human genome rather than lineage-specific transcriptional programs, SynEcts repressed a conserved core of long, IPA-rich HR and FA repair genes (including *BRCA1*, *BRCA2*, *ATM*, *BLM*, *BARD1* and *FANCM*) across five cancer models of distinct tissue origins, resulting in widespread depletion of HR repair proteins and severe impairment of functional HR activity. Beyond DNA repair genes, SynEcts also suppressed major transcriptional regulators, including BRD4, CDK7 and CDK12/13, themselves encoded by long and IPA-rich genes subject to the same premature termination mechanism as HR and FA genes, rendering the transcription elongation machinery vulnerable to its own impairment. Although nascent transcription of these regulators and HR/FA genes declined over similar timescales, steady-state mRNA and protein levels of transcriptional regulators decreased earlier, probably reflecting their relatively short half-lives (Schwanhäusser et al., 2011; Tani et al., 2012; Mathieson et al., 2018). The rapid depletion of these regulators could further reinforce the transcriptional defect during prolonged treatment, although its contribution to the initial inhibition of elongation remains to be established. More broadly, these findings suggest that SynEcts may also provide an indirect means of suppressing transcriptional regulators that are challenging to drug directly.

This multi-target transcriptional mechanism also addresses a major clinical limitation of PARPi therapy: the frequent emergence of resistance through restoration of HR activity via stabilizing secondary *BRCA1/2* alterations or downstream rewiring of the DNA damage response and compensatory repair mechanisms (Johnson et al., 2013; Johnson et al., 2016; Noordermeer and van Attikum, 2019; Dias et al., 2021). In both intrinsically PARPi-resistant *BRCA1*-mutant HCC1937 cells and acquired olaparib-resistant MDA-MB-436 cells that have restored functional HR, lurbinectedin and PM54 simultaneously depleted multiple components of the HR and FA machinery, extinguished reactivated HR activity and restored robust synergy with olaparib. Moreover, the pronounced synergy observed with a secondary PARPi, talazoparib, the ATR inhibitor berzosertib and the ATM inhibitor KU-55933 demonstrates that SynEct-induced BRCAness broadly sensitizes cancer cells to multiple classes of DDR inhibitors.

Our results indicate that a defining feature that distinguishes SynEcts from both pure transcriptional inhibitors (such as CDK12/13 or BET inhibitors) and conventional DNA-damaging agents (such as cisplatin) is their ability to unite transcriptional suppression of DNA repair with intrinsic DNA lesion generation in a single molecule. Whereas cisplatin damages DNA but stimulates HR activity, sublethal doses of lurbinectedin and PM54 deplete HR factors and strongly synergize with olaparib to induce DSBs and apoptosis. Genome-wide γ-H2AX CUT&Tag profiling revealed that PARP inhibition selectively amplifies DNA breaks directly at SynEct-bound active chromatin such as at highly transcribed oncogenes. Using *XPF*-knockout cells, we genetically uncoupled the two arms of SynEct action. Consistent with NER-mediated endonucleolytic processing of SynEct adducts (Feuerhahn et al., 2011; Son et al., 2024), XPF loss abrogates drug-induced γ-H2AX accumulation and abolishes synergy with olaparib, yet leaves *BRCA1/2* repression, functional HR suppression and single-agent cytotoxicity intact. Thus, transcriptionally induced BRCAness and XPF-dependent DNA incision at drug-bound active chromatin represent separable activities whose convergence is required for synergy with PARPi.

The clinical development of SynEcts provides particular relevance to these findings. Lurbinectedin is an approved anticancer agent, including in combination with atezolizumab as maintenance treatment for extensive-stage small-cell lung cancer (Trigo et al., 2020; Paz-Ares et al., 2025), while PM54 is undergoing phase I and phase I/II clinical evaluation in patients with multiple advanced malignancies (ClinicalTrials.gov Identifiers: NCT07839819, NCT07644039). Combinations of lurbinectedin with DDR-targeting agents have also entered clinical investigation. In particular, phase I/II clinical studies demonstrated the feasibility of combining lurbinectedin with olaparib in patients with advanced cancers, although a clinical efficacy advantage remains to be established (Poveda et al., 2021, 2022). Similarly, lurbinectedin combinations with ATR inhibitors are currently being investigated (ClinicalTrials.gov Identifier: NCT04802174). Our findings provide the missing mechanistic foundation for these clinical efforts and a rationale for further evaluation of these strategies, particularly in HR-proficient cancers or tumors displaying acquired PARPi resistance. Future randomized clinical studies incorporating functional measures of HRD and transcriptional biomarkers may help identify patients most likely to benefit from these combinations.

Several mechanistic and translational questions nevertheless remain. Although our findings implicate impaired productive elongation and increased intronic polyadenylation, the relative contributions of reduced RNAPII elongation velocity, prolonged pausing, altered co-transcriptional RNA processing and premature termination remain unresolved. Direct measurement of RNAPII elongation dynamics and perturbation of individual IPA sites would help establish how DNA-bound SynEcts compromise full-length transcription. Similarly, restoring the expression of rapidly depleted transcriptional regulators could clarify whether their loss amplifies the initial elongation defect. On the therapeutic side, the role of XPF-dependent DNA damage in PARP inhibitor sensitization should be evaluated in additional genetic backgrounds, while the relative contributions of transcriptional HR deficiency and drug-induced DNA lesions remain to be functionally dissected. Finally, while the transcriptional mechanism was primarily investigated following acute high-dose exposure, combination efficacy was established at lower concentrations over prolonged treatment, highlighting the need to evaluate these mechanisms under clinically relevant conditions and *in vivo*. Nevertheless, our findings identify a vulnerability of long, IPA-containing DNA repair genes that can be exploited by covalent DNA-binding agents. Importantly, the clinical approval of lurbinectedin and ongoing clinical development of PM54 provide a strong translational rationale for investigating ecteinascidins in combination with PARP inhibitors and other DDR-targeting therapies.

## Material and methods

### Cell culture and treatments

501mel cells were provided by Dr. Ghanem Ghanem; all other cell lines were obtained from the American Type Culture Collection (ATCC). Cell lines are referenced with their respective Research Resource Identifiers (RRID; https://rrid.site): 501mel (RRID:CVCL_4633), DMS53 (RRID:CVCL_1177), A549 (RRID:CVCL_0023), MCF7 (RRID:CVCL_0031), SKOV3 (RRID:CVCL_0532), MDA-MB-436 (RRID:CVCL_0623), and HCC1937 (RRID:CVCL_0290). Cell line identity was verified annually by short tandem repeat (STR) profiling (ATCC authentication service), and cultures were routinely tested for mycoplasma contamination. Cells were maintained at 37°C in 5% CO_2_. 501mel, MDA-MB-436, and HCC1937 cells were cultured in RPMI medium without HEPES (Gibco), supplemented with 10% fetal bovine serum (FBS) and gentamicin. DMS53 cells were maintained in Waymouth’s MB medium (Gibco) supplemented with 10% FBS. A549 cells were cultured in DMEM/Ham’s F-12 (1:1; Gibco) supplemented with 10% FBS. Lentivirus-transduced A549 cells were selected and maintained in medium containing 10 µg/mL puromycin (InvivoGen, QLL-45-04F). MCF7 cells were maintained in DMEM (Gibco) supplemented with 10% FBS, 0.6 µg/mL insulin (Thermo Fisher Scientific), and gentamicin. SKOV3 cells were cultured in McCoy’s 5A medium (Gibco) supplemented with 10% FBS and gentamicin. Lurbinectedin (PM01183), PM54 and respective biotinylated versions were kindly provided by PharmaMar (Madrid, Spain). Olaparib (#S1060), talazoparib (#S7048), berzosertib (#S7102), and KU-55933 (#S1092) were purchased from Selleckchem. THZ531 (#HY-103618) and NVP-2 (#HY-12214A) were obtained from MedChemExpress. Cisplatin (#2210000) and triptolide (#3253) were purchased from Merck and Bio-Techne, respectively. Drug treatments were performed at the concentrations and durations indicated in the respective figure legends, according to the experimental design, with the half-maximal inhibitory concentrations (IC50) on which treatment doses are based listed in **Supplementary Table 1**. For IC50 estimation, cells were seeded at 5 × 10^3^ cells/well in 96-well plates and treated with increasing drug concentrations. After 72 h of incubation, cells were treated with PrestoBlue reagent (ThermoFisher) according to the manufacturer’s instructions. The absorbance per well was measured with a CellInsight CX5 microplate reader (ThermoFisher). Determination of IC50 values was performed by nonlinear curve fitting using the Prism11 statistical software (GraphPad).

### RNA Extraction and RT-qPCR

Total RNA was extracted using the NucleoSpin RNA Plus kit (Macherey-Nagel) according to the manufacturer’s instructions. Reverse transcription was performed using SuperScript IV Reverse Transcriptase (Invitrogen). Quantitative PCR (qPCR) was performed using SYBR Green Master Mix (Roche) on a LightCycler 480 system (Roche). Relative gene expression levels were normalized to 18S rRNA.

### Library preparation and high-throughput sequencing

Sequencing was performed at the GenomEast platform (IGBMC, Strasbourg, France) using an Illumina NextSeq 2000 sequencer. Library preparation and sequencing configurations for each assay are described below.

#### Transient transcriptome sequencing (TT-seq)

501mel cells were treated with DMSO, lurbinectedin, or PM54 (10×IC_50_) for 2, 4, or 6 hours. The nucleoside analog 4-thiouridine (4sU; Glentham Life Sciences, GN6085) was then added to a final concentration of 500 µM for a 10-minute pulse at 37°C in 5% CO_2_. Following labeling, cells were washed with ice-cold 1× PBS and immediately lysed using TRI Reagent (Molecular Research Center Inc., TR 188). Newly synthesized RNAs were purified as previously described (Rabani et al., 2011; Rädle et al., 2013; Schwalb et al., 2016). Briefly, 4sU-labeled total RNA from Drosophila melanogaster spike-in cells was added to 250 µg of labeled total RNA from 501mel cells at a ratio of 1:10 prior to purification. RNA was precipitated and resuspended in 130 µL of RNase-free water (Sigma-Aldrich, 95284), and fragmented using a Covaris E220 Focused-ultrasonicator with the following settings: 1% duty factor, 100 W peak incident power, 200 cycles per burst, for 120 seconds, yielding fragments ranging from ~10 kb to 200 bp. For purification, fragmented RNA was incubated at 60°C for 10 minutes and immediately chilled on ice for 2 minutes to disrupt secondary structures. Biotinylation was performed in biotinylation buffer (100 mM Tris-HCl pH 7.5, 10 mM EDTA) with biotin-HPDP (0.2 mg/mL; Thermo Fisher Scientific, 21341) for 3 hours at room temperature (24°C) in the dark with gentle agitation. Unbound biotin-HPDP was removed by addition of an equal volume of chloroform, followed by centrifugation at 16,000 × g for 5 minutes at 4°C. RNA was precipitated at 16,000 × g for 15 minutes using 1/10 volume of 5 M NaCl and an equal volume of 100% isopropanol. The pellet was washed two times with 75% ethanol and centrifuged again at 16,000 × g for 10 minutes. The RNA pellet was then resuspended in 100 µL of RNase-free water. Biotinylation and purification of 4sU-labeled RNA were performed as previously described (Dölken et al., 2008; Wachutka et al., 2019). Biotinylated RNA was captured using 100 µL of streptavidin-coated µMACS magnetic beads (Miltenyi Biotec, 130-074-101) for 90 minutes at 24°C under gentle agitation. µMACS columns (Miltenyi Biotec) were placed on a MACS MultiStand and equilibrated with washing buffer (100 mM Tris-HCl pH 7.5, 10 mM EDTA, 1 M NaCl, 0.1% Tween-20) prior to sample loading. Columns were subsequently washed sequentially with increasing volumes (600 µL, 700 µL, 800 µL, 900 µL, and 1 mL) of washing buffer. 4sU-labeled RNA was eluted using two successive washes of 200 µL freshly prepared 100 mM DTT. Sequencing libraries were prepared at the GenomEast platform using the Illumina Stranded Total RNA Prep Ligation with Ribo-Zero Plus kit (Illumina), according to the manufacturer’s instructions, and sequenced using paired-end 50-bp reads.

#### Chem-map and CUT&Tag

Cells were seeded in 15-cm dishes and grown to sub-confluency prior to treatment. For Chem-Map experiments, cells were treated for 8 hours with DMSO, biotinylated lurbinectedin (Bio-Lurbi), or biotinylated PM54 (Bio-PM54) at 10×IC_50_. For RNA polymerase II (RNAPII) CUT&Tag experiments, 501mel cells were treated for 8 hours with DMSO, lurbinectedin, PM54, or THZ531 (10×IC_50_), and CUT&Tag was performed using antibodies targeting total RNAPII, RNAPII phosphorylated at serine 2 (Ser2P), or RNAPII phosphorylated at serine 5 (Ser5P). For γ-H2AX CUT&Tag experiments, SKOV3 cells were treated for 72 hours with lurbinectedin or PM54 (0.5×IC_50_), olaparib (5 µM), or their combinations. H3K27ac and H3K27me3 CUT&Tag were performed on DMSO-treated SKOV3 control cells. Chem-Map and CUT&Tag were performed using the CUT&Tag-IT™ Assay Kit (Active Motif, #53160 and #53165) according to the manufacturer’s instructions. Briefly, 1 × 10^5^ cells were bound to concanavalin A-coated beads and incubated overnight at 4°C with primary antibodies. Secondary antibodies were added for 1 hour at room temperature, followed by incubation with pA-Tn5 transposomes. Tagmentation was performed at 37°C for 1 hour. DNA was purified following protein digestion and used for library preparation. Libraries were amplified and purified using two successive SPRI bead clean-ups, then sequenced using paired-end 50-bp reads.

#### Chromatin immunoprecipitation and sequencing (ChIP-seq)

501mel cells were seeded in 15-cm dishes and grown to sub-confluency before treatment with DMSO, lurbinectedin, or PM54 (10×IC_50_) for 8 hours. Following treatment, cells were crosslinked with 1% paraformaldehyde (PFA) for 10 minutes, and fixation was quenched using a 2 M glycine solution (pH 8.0). Cell pellets were lysed in buffer containing 25 mM HEPES (pH 7.8), 10 mM NaCl, 1.5 mM MgCl_2_, 0.5% NP-40, and 1 mM DTT. Isolated nuclei were resuspended in buffer containing 50 mM HEPES-KOH (pH 7.8), 140 mM NaCl, 1 mM EDTA, 1% Triton X-100, 0.1 mM sodium deoxycholate, and 0.1% SDS. Chromatin was sonicated at 4°C using a Q500 sonicator (Qsonica) to obtain DNA fragments ranging from 100 to 500 bp. For each immunoprecipitation, 20 µg of sonicated chromatin was diluted in ChIP dilution buffer (1% Triton X-100, 2 mM EDTA, 20 mM Tris-HCl [pH 7.5], 150 mM NaCl, and 0.01% SDS) and incubated overnight at 4°C with 3 µg of anti-H3K27ac antibody (see antibody table). Antibody–chromatin complexes were captured using a mixture of protein A- and protein G-coupled Dynabeads (Invitrogen) for 2 hours at 4°C. Beads were subsequently washed twice with low-salt wash buffer (1% Triton X-100, 2 mM EDTA, 20 mM Tris-HCl [pH 7.5], 150 mM NaCl, and 0.1% SDS), high-salt wash buffer (1% Triton X-100, 2 mM EDTA, 20 mM Tris-HCl [pH 7.5], 500 mM NaCl, and 0.1% SDS), and TE buffer (100 mM Tris-HCl [pH 7.5] and 10 mM EDTA), and once with LiCl wash buffer (250 mM LiCl, 0.5% NP-40, 1 mM EDTA, 10 mM Tris-HCl [pH 8.0], and 0.5% sodium deoxycholate). Immunoprecipitated chromatin was eluted from the beads in buffer containing 1% SDS and 100 mM NaHCO_3_ for 30 minutes at 65°C. Crosslinks were reversed by overnight incubation at 65°C in the presence of proteinase K (50 µg/mL). DNA was purified using the QIAquick PCR Purification Kit (QIAGEN) and eluted in 30 µL of water. Sequencing libraries were prepared using the MicroPlex Library Preparation Kit (Diagenode), according to the manufacturer’s instructions, and sequenced using paired-end 50-bp reads.

#### 3’-end RNA sequencing

501mel cells were treated for 8 hours with DMSO, lurbinectedin, PM54, cisplatin, or THZ531 at 10×IC_50_ concentrations. Total RNA was extracted using the NucleoSpin RNA Plus kit (Macherey-Nagel). Strand-specific 3’-end mRNA sequencing libraries were prepared using the QuantSeq 3’ mRNA-Seq V2 Library Prep Kit REV (Lexogen), according to the manufacturer’s instructions, and sequenced using single-end 100-bp reads.

#### Bulk RNA-sequencing

501mel, DMS53, A549, MCF7, and SKOV3 cells were treated with DMSO, lurbinectedin, or PM54 at 10×IC_50_ for 8 hours. 501mel and SKOV3 cells were treated with DMSO, TPL, NVP-2, THZ531 or cisplatin at 10×IC_50_ for 8 hours. Total RNA was extracted as described above and used to prepare sequencing libraries using the Illumina Stranded Total RNA Prep Ligation with Ribo-Zero Plus kit (Illumina), according to the manufacturer’s instructions. Libraries were sequenced using paired-end 50-bp reads.

### Sequencing data processing and computational analyses

For gene-level analyses, genes were restricted to annotated protein-coding genes with detectable expression (non-zero signal) in the corresponding transcriptomic dataset. TT-seq data were used to define the expressed gene universe for 501mel cells, whereas bulk RNA-seq data were used for the other cancer cell lines. Gene length was defined as the genomic distance between the transcription start site (TSS) and transcription end site (TES). Genes were classified into four length categories: very short (1–7 kb), short (7–20 kb), medium (20–60 kb), and long (>60 kb).

#### TT-seq data processing and analysis

Adapter sequences, poly(A) stretches, and low-quality bases (Phred score <20) were removed using Cutadapt v4.2 (Martin, 2011), and reads shorter than 40 nucleotides were discarded. Ribosomal RNA reads were filtered using Bowtie2 v2.3.5 (Langmead and Salzberg, 2012) against RefSeq and GenBank rRNA sequences. Sequencing quality was assessed using FastQC v0.11.9 and RSeQC v5.0.1 (Wang et al., 2012). Remaining reads were aligned to a combined reference genome comprising Homo sapiens (hg19, Ensembl release 75) and Drosophila melanogaster (BDGP6, Ensembl release 93) using STAR v2.7.10b (Dobin et al., 2013). Only uniquely mapped reads were retained for downstream analyses. Gene-level read counts were quantified using Ensembl release 75 annotations, retaining only unambiguously assigned reads. To account for global transcriptional changes, normalization factors were calculated from Drosophila spike-in reads using the median-of-ratios method and applied to human gene counts. Differential transcription analysis was performed using DESeq2 v1.34.0 (Love et al., 2014) with spike-in-derived size factors and Wald tests. P values were adjusted using the Benjamini–Hochberg method, and log_2_ fold-change shrinkage was performed using apeglm. Genes with an adjusted P value <0.01 and positive or negative log_2_ fold changes were classified as significantly upregulated or downregulated, respectively. Outlier detection and independent filtering were applied using DESeq2. Genome-wide coverage tracks were generated using deepTools bamCoverage (Ramírez et al., 2016), with RPKM normalization used for metagene profiles and transcription elongation analyses. To assess transcription elongation, promoter-proximal regions were defined from –30 to +300 bp relative to the transcription start site (TSS), and gene bodies from +300 bp downstream of the TSS to the transcription end site (TES). Regional TT-seq signal densities were quantified, and the elongation index (EI) was calculated as the ratio of gene-body to promoter-proximal signal density. Treatment-induced changes in EI were expressed as Δlog_2_(EI) = log_2_(EI_treatment) – log_2_(EI_DMSO). Genes lacking detectable TT-seq signal in either the promoter-proximal region or gene body were excluded from elongation index calculations.

#### Chem-Map, CUT&Tag and ChIP-seq data processing and analysis

Chem-Map, CUT&Tag and H3K27ac ChIP-seq sequencing reads were trimmed using Cutadapt v1.18 and aligned to the human reference genome (hg19) using Bowtie2 (-N 1 -X 1000). Trimming parameters of -m 5 and -e 0.1 were applied to γH2AX CUT&Tag and H3K27ac ChIP-seq data. Reads overlapping ENCODE blacklist regions and PCR duplicates were excluded. Genome-wide coverage tracks were generated using deepTools bamCoverage, with fragment-length extension and RPKM normalization. A bin size of 10 bp was used for γH2AX CUT&Tag and H3K27ac ChIP-seq. For γH2AX CUT&Tag, Drosophila melanogaster spike-in reads were additionally aligned to the BDGP6 reference genome. Spike-in normalization factors were calculated from the number of Drosophila-aligned reads in each sample relative to their mean across samples, with scaling factors defined as the inverse of these ratios. Both RPKM-normalized and spike-in-normalized coverage tracks were generated. Peak calling for Chem-Map and CUT&Tag was performed using MACS2 v2.2.7.1 (Zhang et al., 2008), including BEDPE mode where appropriate. For RNAPII CUT&Tag analyses, promoter-proximal regions were defined from –30 to +300 bp relative to the transcription start site (TSS), and gene bodies from +300 bp downstream of the TSS to the transcription end site (TES). Regional signal densities were quantified using deepTools. The RNAPII retention index (RI) was calculated as the ratio of promoter-proximal Ser5P signal density to gene-body Ser2P signal density. Treatment-induced changes were expressed as Δlog_2_(RI) = log_2_(RI_treatment) − log_2_(RI_DMSO). Genes lacking detectable promoter-proximal RNAPII Ser5P signal or gene-body RNAPII Ser2P signal were excluded from retention index calculations. To investigate the relationship between ecteinascidin binding and transcriptional elongation, Bio-Lurbi and Bio-PM54 binding peaks were annotated using HOMER (Heinz et al., 2010), and intragenic sites were identified from peaks assigned to intronic, exonic, or untranslated regions, excluding promoter-proximal sites within 300 bp of the TSS. The number of intragenic binding sites was calculated for each gene, and genes were classified according to whether they contained at least one or at least two intragenic peaks. The proportion of genes in each gene-length category meeting these criteria was calculated separately for Bio-Lurbi and Bio-PM54. RNAPII occupancy was quantified around intragenic drug-binding sites using normalized CUT&Tag signals. To assess local transcriptional arrest, TT-seq signals were quantified upstream (–3 to –0.5 kb) and downstream (+0.5 to +5 kb) of intragenic binding sites, and the localized arrest index was calculated as log₂[(downstream signal + 0.01)/(upstream signal + 0.01)]. Relative transcriptional processivity was evaluated around the first intragenic binding site of each gene by comparing treatment-induced TT-seq log₂ fold changes upstream (TSS + 300 bp to 500 bp before the binding site) and downstream (500 bp after the binding site to TES). The relative processivity index was calculated as log₂FC_downstream – log₂FC_upstream, using a pseudocount of 0.01 for signal ratios. Previously published ATAC-seq data from 501mel cells were obtained from our earlier study (Cigrang et al., 2025) and used to assess chromatin accessibility. These data were originally processed using the ENCODE ATAC-seq pipeline v2.0.2 with the hg19 reference genome.

#### 3’-end RNA-seq data processing and polyadenylation analyses

Single-end 3’-end RNA-seq reads were quality-controlled using FastQC v0.12.1 and MultiQC v1.29 (Ewels et al., 2016). Lexogen adapter sequence, poly(A) stretches, and low-quality bases were trimmed using Cutadapt v4.5 (Phred quality cutoff of 20; minimum read length of 20 nt). Reads were aligned to the human hg19 reference genome using STAR v2.7.11a and GENCODE v19 (Harrow et al., 2012) annotations. Uniquely mapped primary reads were retained, and strand orientation was corrected according to the Lexogen QuantSeq REV library configuration. Strand-specific genomic 3’-end coordinates were extracted and collapsed into single-nucleotide sites while retaining read counts. Candidate poly(A) regions were identified independently for each condition using MACS2 (q < 0.05; --nomodel --extsize 100 --shift 0). Peak strand was assigned from overlapping exact 3’-end reads, requiring ≥70% strand-specific support, and the position with the highest read support was selected as the dominant cleavage site. Potential internal-priming artifacts were identified by examining strand-specific sequences 100 bp upstream and 50 bp downstream of each dominant cleavage site. Sites lacking any of 12 established polyadenylation-signal (PAS) hexamers upstream and containing an A-rich downstream sequence (≥22 adenines within a 25-nt window) were excluded. PAS motif distributions were analyzed relative to dominant cleavage sites. For each treatment, poly(A) sites identified in that treatment and in DMSO were merged into a comparison-specific union set. Read counts were quantified at these sites across individual biological replicates, and differential poly(A)-site abundance was assessed using DESeq2 by comparing each treatment against DMSO. Sites with an adjusted P value <0.05 and a log_2_ fold change ≥1 or ≤–1 were classified as significantly treatment-enriched or DMSO-enriched, respectively. Sites were annotated using GENCODE v19 according to a hierarchical classification of transcription end site (TES; –200 to +600 bp), exon, intron, and intergenic regions. Genes containing at least one intronic poly(A) site were classified as IPA-positive (IPA+), whereas those without identified intronic sites were classified as IPA-negative (IPA–). The relative position of treatment-enriched intronic poly(A) sites along genes was calculated using the midpoint of each site, normalized to the genomic distance between the transcription start site (TSS) and transcription end site (TES), while accounting for gene orientation. Relative positions ranged from 0 (TSS) to 1 (TES). To investigate the association between intronic polyadenylation (IPA) and transcriptional repression, TT-seq and RNAPII Ser2P CUT&Tag signals were quantified upstream (–3,000 to –500 bp) and downstream (+500 to +5,000 bp) of IPA sites, and downstream-to-upstream signal ratios were compared between treatments. The relationship between gene length, IPA status, and significant transcriptional downregulation was assessed using binomial logistic-regression models incorporating a gene-length × IPA-status interaction, evaluated by likelihood-ratio tests. IPA prevalence and transcriptional responses were additionally compared between homologous recombination/Fanconi anemia and housekeeping gene sets.

#### Bulk RNA-sequencing analysis

Adapter sequences and low-quality bases (Phred score < 20) were trimmed using cutadapt v1.10, and reads shorter than 40 nucleotides after trimming were discarded. Ribosomal RNA reads were removed using Bowtie2 v2.2.8. Remaining reads were aligned to the human reference genome (hg19/GRCh37) using STAR v2.5.3a. Gene-level read quantification was performed using HTSeq-count v0.6.1p1 in union mode, based on Ensembl gene annotations (release 75). Only uniquely mapped and unambiguously assigned reads were retained for downstream analyses. Differential gene expression analysis was performed using DESeq2 v1.16.1. Read counts were normalized using the median-of-ratios method, and differential expression was assessed using Wald tests. Genes with high Cook’s distances were excluded, and independent filtering based on mean normalized counts was applied. P-values were adjusted for multiple testing using the Benjamini–Hochberg method. Genes with an adjusted P value < 0.001 and |log2(FC)| > 0.415 relative to DMSO were considered significantly deregulated.

#### Sequencing replicate quality control and downstream analyses

Reproducibility between biological replicates was assessed using deepTools multiBamSummary, followed by Spearman correlation analyses visualized as scatterplots and heatmaps. Following confirmation of high reproducibility, replicate BAM files were merged using SAMtools merge (Danecek et al., 2021). Merged datasets were used to generate coverage tracks for visualization, metagene profiles, correlation analyses, and the calculation of transcription elongation (EI) and RNAPII retention (RI) indices. For γH2AX CUT&Tag, reproducibility between spike-in-normalized BigWig tracks was assessed using deepTools multiBigwigSummary, and replicate tracks were subsequently averaged using bigwigAverage. Differential expression analyses using DESeq2 were performed using read counts from individual biological replicates rather than merged datasets.

#### Functional enrichment and statistical analyses

Functional enrichment analyses of differentially expressed or transcribed genes were performed using Enrichr and Metascape (Kuleshov et al., 2016; Zhou et al., 2019), including Gene Ontology (GO) and Kyoto Encyclopedia of Genes and Genomes (KEGG) pathway annotations. Statistical comparisons between two independent groups were performed using two-sided Mann–Whitney U tests, whereas comparisons involving multiple groups were performed using Kruskal–Wallis tests followed by Dunn’s multiple-comparison tests, as appropriate. Correlation analyses were performed using Pearson’s or Spearman’s correlation coefficients, as indicated. Additional statistical procedures specific to individual analyses are described in their corresponding Methods subsections and figure legends. Data processing, statistical analyses, and visualization were performed using Python, R (RStudio), and GraphPad Prism11 (GraphPad Software). Genomic signal profiles and heatmaps were generated using deepTools, and Venn diagrams were generated using DeepVenn.

### Gene Set Curation

Gene sets used in this study were curated from published sources. DNA repair pathway sets were assembled from KEGG pathway annotations supplemented with the DNA damage response gene set of Olivieri et al. (2020). HR and FA genes were additionally analysed as a combined set (HR + FA, *n* = 102). Housekeeping genes (*n* = 394) were taken from the HSIAO_HOUSEKEEPING_GENES signature (Hsiao et al., 2001; Liberzon et al., 2015). A BRCAness signature (*n* = 268) was assembled as the union of the PARP inhibitor sensitizer genes of Zimmermann et al. (2018) and the BRCAness genes of Lord and Ashworth (2016). A transcriptional homologous recombination deficiency (HRD) signature was assembled as the union of the signatures of Peng et al. (2014) and Beinse et al. (2022), each partitioned into genes reported to be up- or downregulated in HR-deficient tumors. Before each analysis, gene sets were intersected with the expressed gene universe of the relevant dataset. The complete lists, with both curated and analysed gene numbers, are provided in **Supplementary Table 3**.

### Gene set enrichment analysis

Pre-ranked GSEA was performed with GSEApy v1.3.0 (Fang et al., 2023) separately for each of the ten cell line–compound comparisons. Protein-coding genes were ranked by DESeq2 log2(FC) versus DMSO. Curated HR + FA, BRCAness and housekeeping gene sets were tested. Scoring used the weighted enrichment statistic (p = 1), and significance was assessed with 1,000 gene-set permutations. Normalized enrichment scores (NES) and false discovery rate (FDR) q values are reported. q < 0.05 was considered significant, and values below the permutation limit are given as q < 0.001.

### Transcriptional HRD score

A single transcriptional HRD score was computed for each cell line and treatment by single-sample gene set enrichment analysis (ssGSEA; Barbie et al., 2009) of the combined HRD signature, using gseapy v1.3.0 with rank normalisation applied to log2(normalised counts + 1) expression values. The score was defined as NES(up-in-HRD) – NES(down-in-HRD), so that higher values indicate a more HR-deficient-like transcriptome. Scores were compared across DMSO, lurbinectedin and PM54 with cell line as the matched biological unit (*n* = 5) by repeated-measures one-way ANOVA with Dunnett’s post-hoc test against DMSO, and by two-tailed paired t-tests for individual drug-versus-DMSO comparisons.

### Protein extraction and Western Blotting

For whole-cell protein extraction, cells were washed once with ice-cold PBS, pelleted, and resuspended in LSDB 0.5 M buffer containing 500 mM KCl, 50 mM Tris-HCl (pH 7.9), 20% glycerol, 1% NP-40, 1 mM DTT, and phosphatase and protease inhibitor cocktails. Cells were lysed by three freeze–thaw cycles consisting of immersion in liquid nitrogen followed by thawing in a 37°C water bath. Cell lysates were centrifuged at 11,000 × g for 15 minutes to remove cellular debris. Protein extracts were separated by SDS–polyacrylamide gel electrophoresis (SDS-PAGE) and transferred onto nitrocellulose or polyvinylidene difluoride (PVDF) membranes. PVDF membranes were used preferentially for the detection of high-molecular-weight proteins, including BRCA1 and BRCA2. Membranes were incubated overnight at 4°C with primary antibodies (see antibody table) diluted in PBS containing 5% dry milk powder and 0.01% Tween-20. Membranes were subsequently incubated with horseradish peroxidase (HRP)-conjugated secondary antibodies (Jackson ImmunoResearch) for 1 hour at room temperature. Protein signals were visualized using an enhanced chemiluminescence (ECL) detection system (GE Healthcare).

### Homologous Recombination Activity Assay

Homologous recombination activity was measured with the HR Assay Kit (Norgen Biotek, SKU 35600) according to the manufacturer’s instructions. Cells were treated with lurbinectedin, PM54 or cisplatin at 5× IC50 for 12 h, or, for the knockdown arm, transfected 72 h earlier with siRNA targeting BRCA1 or BRCA2 or with a non-targeting control siRNA. Cells were then co-transfected with 500 ng each of the dl-1 and dl-2 deletion-mutant plasmids using FuGENE HD (Promega). Twelve hours after transfection, DNA was extracted with the QIAamp DNA Mini Kit (QIAGEN) and recombination products were quantified by qPCR with the primer sets supplied with the kit, normalised to plasmid DNA measured with universal primers against the plasmid backbone.

### Generation of PARP Inhibitor-resistant Cell Lines

To generate acquired resistance to PARP inhibitors (PARPi), BRCA1-mutated MDA-MB-436 cells were continuously exposed to gradually increasing concentrations of olaparib or talazoparib. Drug concentrations were progressively increased until cells were able to proliferate in the presence of concentrations at least 10-fold higher than their respective initial IC_50_ values. To minimize potential confounding effects associated with ongoing drug exposure, resistant cell lines were maintained in drug-free medium for at least two weeks before use in transcriptional and cell viability assays.

### Cell viability and drug treatment assays

Cells were seeded in 96-well plates at densities ranging from 5,000 to 10,000 cells per well, depending on the cell line, and treated for 72 hours with increasing concentrations of lurbinectedin (0.005–5 nM), PM54 (0.005–5 nM), cisplatin (1–25 µM), or olaparib (1–100 µM), either individually or in combination. Cell viability was assessed using PrestoBlue Cell Viability Reagent (Thermo Fisher Scientific) according to the manufacturer’s instructions. Viability signals were measured using a CellInsight CX5 High Content Screening platform (Thermo Fisher Scientific), and cell viability was expressed as a percentage relative to DMSO-treated controls. For low-dose viability assays, 100,000–200,000 cells were seeded per well in 6-well plates, depending on the cell line, and treated for 72 hours with lurbinectedin or PM54 (0.5×IC_50_) and olaparib (1–10 µM, depending on the cell line), either individually or in combination. Following treatment, cells were washed once with PBS, fixed with 4% paraformaldehyde (PFA) for 10 minutes, and stained with 0.2% crystal violet solution for 15 minutes. Wells were subsequently washed twice with deionized water, air-dried, and scanned. Crystal violet staining was solubilized using 1% SDS solution in water, and absorbance was measured at 590 nm using a Synergy HTX microplate reader (BioTek). Cell density was expressed relative to DMSO-treated controls.

### Drug combination and synergy analysis

Synergistic interactions between lurbinectedin, PM54, or cisplatin and PARP inhibitors (olaparib or talazoparib), the ATM inhibitor KU-55933, or the ATR inhibitor berzosertib were assessed using the Highest Single Agent (HSA) reference model (Berenbaum, 1989; Duarte and Vale, 2022) implemented in the SynergyFinder+ web tool (Zheng et al., 2022; https://synergyfinderplus.org). Positive HSA synergy scores indicate a combination effect exceeding that of the most effective single agent, whereas negative scores indicate antagonism and a score of zero corresponds to the HSA additivity reference. The magnitude of the HSA score reflects the extent of deviation from the reference model. Dose–response curves were generated from cell viability assays, and Combination Index (CI) and Dose-Reduction Index (DRI) values were calculated using the Chou–Talalay method (Chou, 2010) with CompuSyn software (http://www.combosyn.com). CI values below 1 were interpreted as synergistic, values equal to 1 as additive, and values above 1 as antagonistic. DRI values above 1 indicated favorable dose reduction, values equal to 1 indicated no dose-reduction advantage, and values below 1 indicated unfavorable dose reduction.

### γH2AX detection by immunofluorescence

Cells were seeded on coverslips in 24-well plates and treated for 72 hours with low concentrations of lurbinectedin, PM54, or cisplatin (0.5×IC_50_) and olaparib (1–10 µM, depending on the cell line), either individually or in combination. Following treatment, cells were fixed with 4% paraformaldehyde for 10 minutes, permeabilized with 0.1% Triton X-100, and blocked in PBS containing 5% bovine serum albumin (BSA). Cells were incubated overnight at 4°C with an anti-γH2AX (Ser139) primary antibody (clone JBW301, Millipore; 1:500 dilution). The following day, cells were incubated with Alexa Fluor-conjugated secondary antibodies diluted in PBS containing 5% BSA for 1 hour at room temperature. Nuclei were counterstained with DAPI. Fluorescence images were acquired using a Leica TCS SP5 inverted confocal microscope, and γH2AX fluorescence intensity was quantified using Fiji (ImageJ) (Schindelin et al., 2012). At least 150 cells per condition were analyzed across three independent biological replicates.

### Neutral comet assays

Neutral comet assays were performed using the CometAssay Single Cell Gel Electrophoresis Assay Kit (Bio-Techne, #4250-050-K) according to the manufacturer’s instructions. Briefly, cells were seeded in 6-well plates and treated with low concentrations of lurbinectedin, PM54, and olaparib, as described for the cell viability assays. After 72 hours, cells were harvested and washed twice with ice-cold PBS. Approximately 5,000 cells were suspended in low-melting-point agarose (LMAgarose) and embedded onto comet assay slides. Slides were incubated at 4°C for 30 minutes to allow the agarose to solidify, followed by overnight incubation in neutral lysis buffer at 4°C. The following day, electrophoresis was performed at 21 V for 45 minutes under neutral conditions. Slides were subsequently immersed in DNA precipitation solution, followed by 70% ethanol for 30 minutes, and dried at 37°C for 15 minutes. DNA was stained with SYBR Gold Nucleic Acid Gel Stain (Invitrogen, #S11494) for 30 minutes in the dark. Images were acquired using a Leica TCS SP5 inverted confocal microscope, and comet tail moments were quantified using CometScore 2.0 software. At least 50 cells per biological replicate were analyzed for each condition, across three independent biological replicates.

### Apoptosis analyses by flow cytometry

Cells were seeded in 6-well plates at densities ranging from 100,000 to 200,000 cells per well and treated for 72 hours with lurbinectedin, PM54, or cisplatin (0.5×IC_50_) and olaparib (1–10 µM, depending on the cell line), either individually or in combination. Following treatment, cells were harvested, washed, and stained with Annexin V conjugated to allophycocyanin (Annexin V–APC; BD Biosciences) according to the manufacturer’s instructions. Fluorescence measurements were acquired using a BD LSRFortessa flow cytometer, and data were analyzed using FlowJo software. The Annexin V–APC fluorescence threshold was established using the upper 20% of fluorescence intensities in DMSO-treated control cells. The percentage of cells displaying fluorescence intensity equal to or above this threshold was subsequently calculated for each treatment condition.

### siRNA Transfection

Cells were seeded in 6-well plates at a density of 150,000 cells per well and transfected with 25 nM ON-TARGETplus SMARTpool siRNAs (Horizon Discovery) using Lipofectamine RNAiMAX (Thermo Fisher Scientific), according to the manufacturer’s instructions. The transfection medium was replaced after 24 h, and cells were harvested 72 h after transfection for subsequent analyses.

### Generation of XPF knockout cells

A549 cells were transduced with lentiviral CRISPR-Cas9 constructs expressing either a guide RNA (gRNA) targeting XPF (5’-TGGAACTGCTCGACACTGAC-3’) or a non-targeting control gRNA. Transduced cells were enriched by fluorescence-activated cell sorting (FACS), followed by puromycin selection. Single-cell clones were subsequently isolated to establish stable XPF knockout (KO) and control cell lines.

### Statistics and reproducibility

Sequencing experiments were performed in two biological replicates unless otherwise stated, except Chem-map which was performed in three; all other experiments were performed in three biological replicates. Immunoblots and microscopy images are representative of three independent biological replicates. For imaging and comet assays, n refers to the number of individual nuclei or comets analysed, pooled across three biological replicates. Unless stated otherwise, all tests were two-sided and P values below 0.05 were considered significant. The statistical test, the number of observations and the meaning of n are stated in respective figure legends.

## Data availability

Sequencing data generated in this study have been deposited in the NCBI Gene Expression Omnibus (GEO) under the SuperSeries accession GSE355606, which comprises the following SubSeries: GSE355549 (TT-seq), GSE355548 (bulk RNA-seq), GSE355545 (3’ mRNA-seq), GSE355546 (CUT&Tag for total RNAPII, RNAPII Ser2P and Ser5P, γ-H2AX, H3K27ac and H3K27me3, and Chem-map), and GSE355547 (H3K27ac ChIP-seq). ATAC-seq, Chem-map and DMSO-treated RNAPII CUT&Tag data from 501mel cells, and bulk RNA-seq data from 501mel and DMS53 cells treated with lurbinectedin or PM54, were previously published (Cigrang et al., 2025) and are available under accession GSE256103. Any further information is available from the corresponding author on request.

## Antibodies and oligonucleotides

Primary and secondary antibodies used in this study, including their suppliers, catalog numbers, Research Resource Identifiers (RRIDs), and working concentrations or dilutions, are listed in **Supplementary Table 5**. Oligonucleotide primer sequences used for RT-qPCR and other PCR-based analyses are provided in **Supplementary Table 5**.

## Author contributions

Conceptualization: JO, MC, FC Methodology: JO, MC

Investigation: JO, MC, MN, CCa, AH, MJG, PA, MLR, CCu

Analysis of data: JO, MC, TY, MJ, GD, FC

Funding acquisition: FC Supervision: FC

Writing – original draft: JO, MC

Writing – review & editing: JO, MC, FC

## Resource availability

Further information and requests for resources and reagents should be directed to and will be fulfilled by the Lead Contact, Frédéric Coin.

## Acknowledgements

This study was supported by the Fondation pour la Recherche Médicale (Equipe FRM 2026-2029), the Institut National du Cancer (INCa) (INCa_18353), the Fondation ARC (Projets Fondation ARC 2025), the grant ANR-10-LABX-0030-INRT, a French State fund managed by the Agence Nationale de la Recherche under the frame program Investissements d’Avenir ANR-10-IDEX-0002-02. This work of the Interdisciplinary Thematic Institute IMCBio+, as part of the ITI 2021-2028 program of the University of Strasbourg, CNRS and Inserm, was supported by IdEx Unistra (ANR-10-IDEX-0002), and by SFRI-STRAT’US project (ANR-20-SFRI-0012) and EUR IMCBio (ANR-17-EURE-0023) under the framework of the France 2030 Program. Sequencing was performed by the IGBMC GenomEast platform, a member of the “France Génomique” consortium (ANR-10-INBS-0009). We thank A. Maglott-Roth from the IGBMC phenotypic analysis and cell screening facility for help with the cell viability assays. We also thank the IGBMC PluriCell East, CytoEast, Light microscopy, and Molecular biology and virus platforms. JO was supported by the Fondation ARC. CC was supported by the Fondation pour la Recherche Médicale, grant number «ECO202406019123 »

---

**Supplementary Fig. 1.**
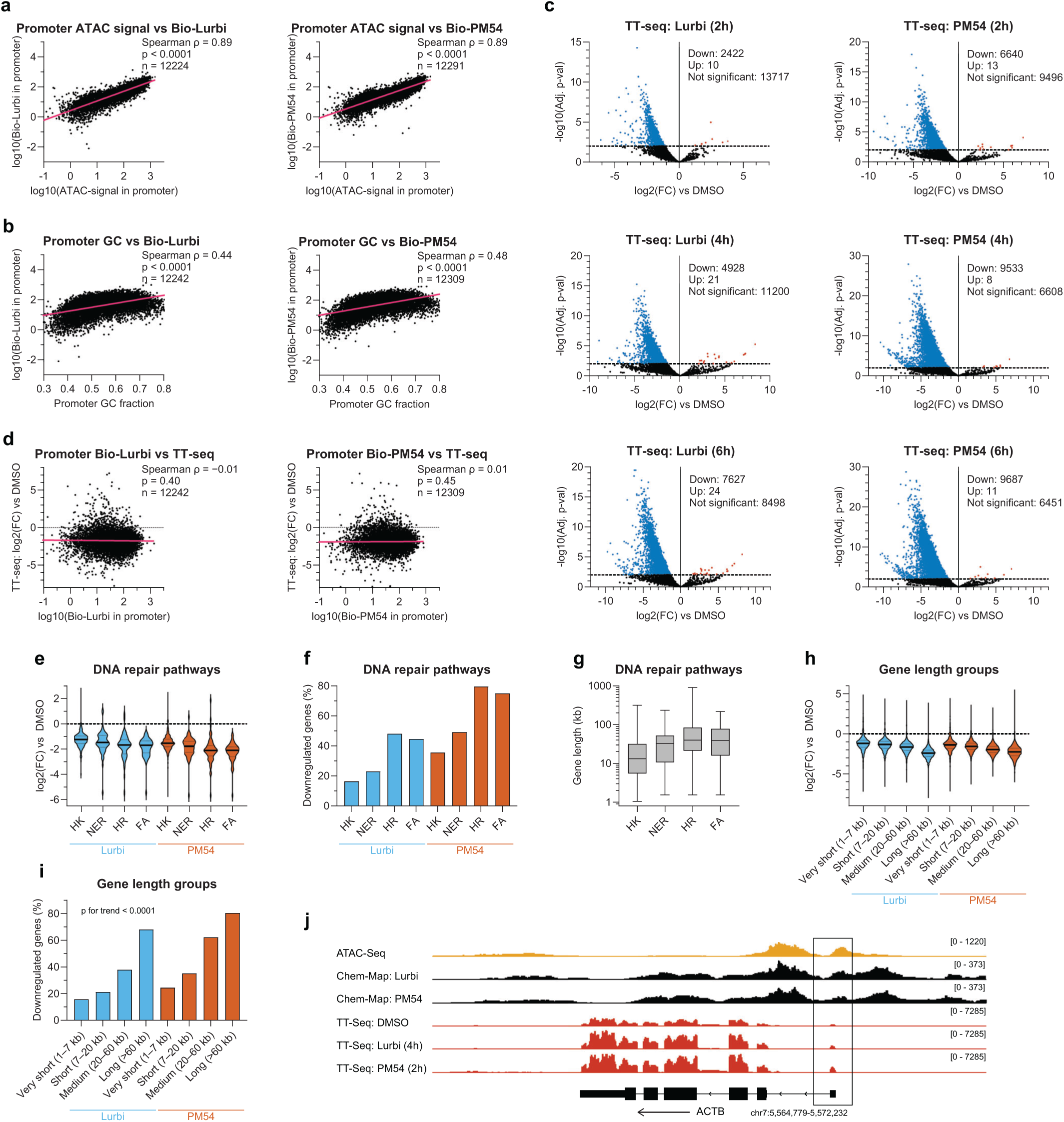
Ecteinascidin-induced transcriptional repression is independent of promoter drug binding and strongest for long DNA repair genes. 501mel cells were treated as in Fig. 1. **a**,**b**, Promoter Chem-map signal for Bio-Lurbi (left) and Bio-PM54 (right) plotted against promoter ATAC-seq signal (**a**) and promoter GC fraction (**b**). Linear fit and Spearman correlations are indicated. **c**, Volcano plots of TT-seq changes after 2, 4 and 6 h of treatment with Lurbi (left) or PM54 (right). Significantly downregulated genes (adjusted *P* < 0.01, above the dashed line) are shown in blue, upregulated genes in red and non-significant genes in grey, with gene numbers indicated. **d**, TT-seq log2(FC) plotted against promoter Chem-map signal for Bio-Lurbi (left) and Bio-PM54 (right), with linear fit and Spearman correlation indicated. **e**–**g**, TT-seq log2(FC) relative to DMSO displayed with median and quartiles (**e**), percentage of significantly downregulated genes (**f**) and gene length displayed as box plots with interquartile ranges (**g**) for housekeeping (HK), nucleotide excision repair (NER), homologous recombination (HR) and Fanconi anemia (FA) genes (**Supplementary Table 3**). **h**,**i**, TT-seq log2(FC) relative to DMSO displayed with median and quartiles (**h**) and percentage of significantly downregulated genes with Cochran–Armitage test P-value for trend (**i**) in each gene-length class defined in Fig. 1. **j**, Genome browser tracks of ATAC-seq, Chem-map and TT-seq signal at the *ACTB* gene. The box highlights the promoter region.

**Supplementary Fig. 2.**
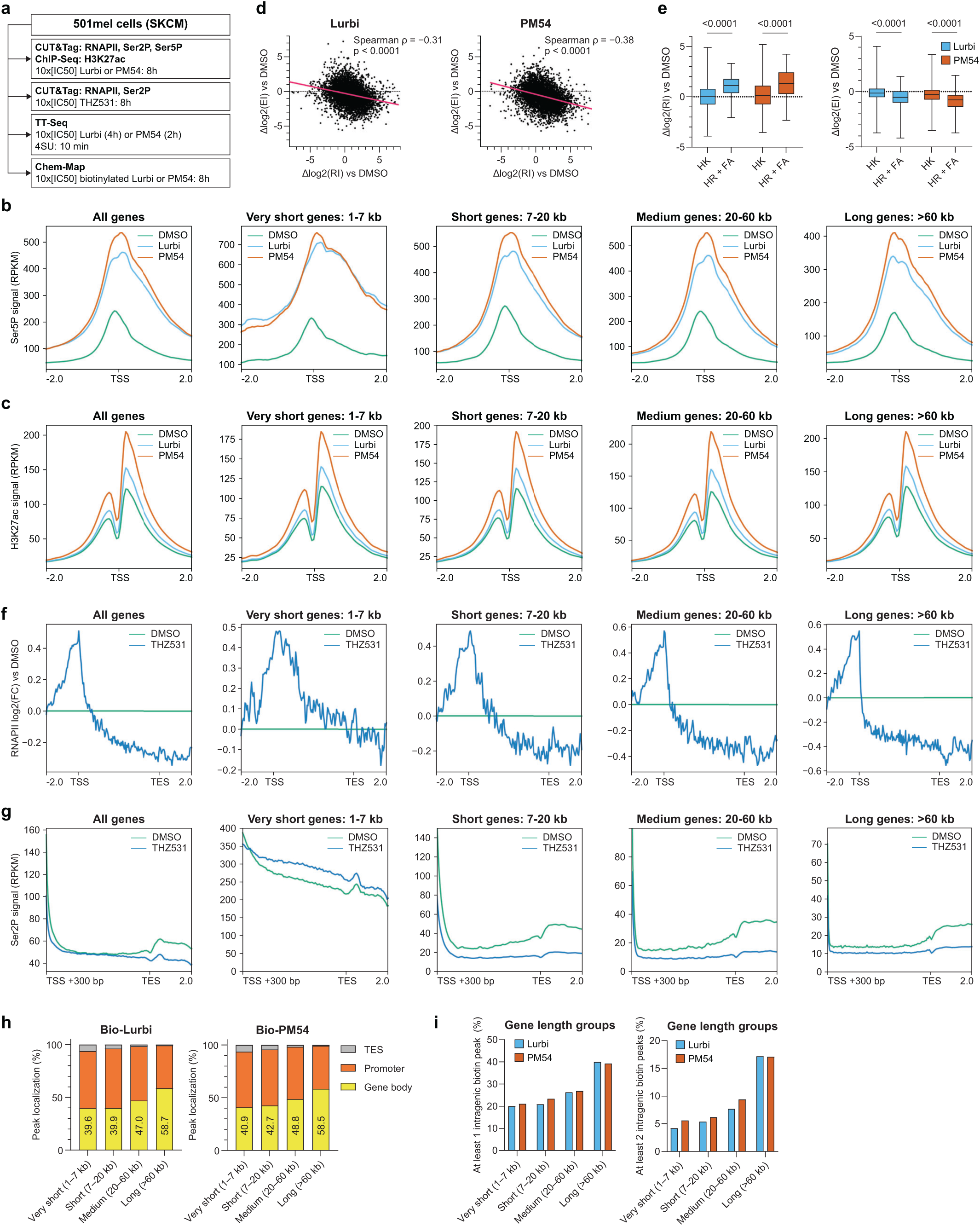
Ecteinascidins intragenically bind long genes and phenocopy CDK12/13 inhibition in impairing RNAPII elongation. **a**, Schematic of the experimental design in 501mel cells related to Fig. 2: CUT&Tag for RNAPII, Ser2P, Ser5P and ChIP-Seq for H3K27ac after treatment with Lurbi or PM54 at 10×IC_50_ for 8 h, CUT&Tag for RNAPII and Ser2P after treatment with CDK12/13 inhibitor THZ531 at 10×IC_50_ for 8 h, with TT-seq and Chem-map as in Fig. 1. CUT&Tag, ChIP-Seq and TT-seq were performed in two biological replicates, and Chem-map in three. Genes and length classes are as defined in Fig. 1 unless stated otherwise. **b**,**c**, Average Ser5P CUT&Tag (**b**) and H3K27ac ChIP-Seq (**c**) metagene profiles around the TSS (±2 kb), across all expressed genes and each gene-length class. **d**, Change in elongation index (Δlog_2_EI) plotted against change in retention index (Δlog_2_RI) relative to DMSO for each expressed gene (*n* = 9,415) after treatment with Lurbi (left) or PM54 (right), with linear fit and Spearman correlation indicated. **e**, Change in retention index (Δlog_2_RI, left) and elongation index (Δlog_2_EI, right) for HK genes and HR + FA genes. Boxes show the median and interquartile range and whiskers the full range. *P* values were calculated by Mann–Whitney test. **f**,**g**, CUT&Tag metagene profiles of average change in total RNAPII occupancy (log2(FC) vs. DMSO; **f**) and average Ser2P occupancy (from TSS + 300 to TES; **g**) across all expressed genes and the four gene-length classes after treatment with THZ531. **h**, Genomic distribution of Bio-Lurbi (left) and Bio-PM54 (right) Chem-map peaks across gene bodies, promoters and TES regions in each gene-length class. Numbers indicate the percentage of peaks located within gene bodies. **i,** Percentage of genes harboring at least one (left) or at least two (right) Chem-map peaks within the gene body (intragenic biotin peaks) across each gene-length class.

**Supplementary Fig. 3.**
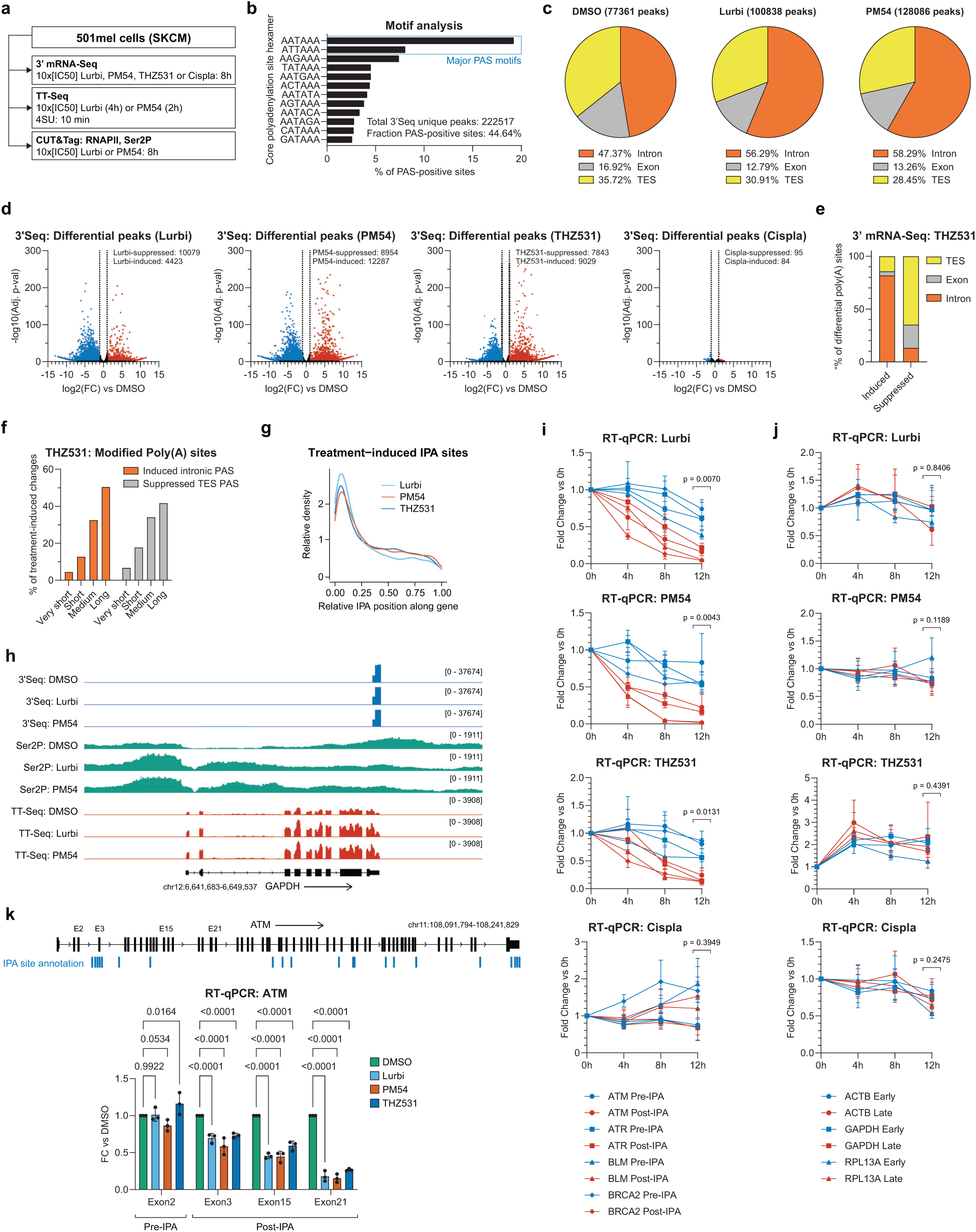
Ecteinascidins and CDK12/13 inhibition, but not cisplatin, induce IPA-dependent premature transcription termination. **a**, Schematic of the experimental design, related to Fig. 3. 501mel cells were treated with Lurbi, PM54, THZ531 or Cispla at 10×IC_50_ for 8 h and analyzed by 3’ mRNA-seq (two biological replicates), with TT-seq and RNAPII/Ser2P CUT&Tag performed as in Figs. 1 and 2. Genes and length classes are as defined in Fig. 1, unless stated otherwise. **b**, Frequency of core polyadenylation signal (PAS) hexamer motifs among PAS-positive 3’ mRNA-seq sites (44.64% of 222,517 total unique peaks; major canonical PAS motifs AATAAA and ATTAAA are highlighted in blue). **c**, Distribution of 3’ mRNA-seq peaks across introns, exons and TES in DMSO- (77,361 peaks), Lurbi- (100,838 peaks) and PM54-treated (128,086 peaks) cells. **d**, Volcano plots of differential poly(A) sites significantly induced (red) or suppressed (blue) by each treatment (adjusted P < 0.05 and |log2(FC)| > 1 relative to DMSO; non-significant sites in black), with peak counts indicated. **e**, Genomic distribution of poly(A) sites significantly induced or suppressed by THZ531 across introns, exons and TES regions. **f**, Distribution of THZ531-induced intronic poly(A) (IPA) sites and suppressed TES sites across the gene-length classes. **g**, Relative density of treatment-induced IPA sites along normalized gene bodies (0, TSS; 1, TES). **h**, Genome browser tracks at the *GAPDH* gene, shown as in Fig. 3k. **i**,**j**, RT-qPCR time courses after treatment with Lurbi, PM54, THZ531 or cisplatin (10× IC_50_), measured with primers upstream (pre-IPA, blue) and downstream (post-IPA, red) of IPA sites in *ATM*, *ATR*, *BLM* and *BRCA2* (**i**), or with early and late gene body-targeting primer pairs in the control genes *ACTB*, *GAPDH* and *RPL13A* which do not contain significant IPAs (**j**). Values are relative to 0 h and shown as mean ± s.d. of three biological replicates. *P* values at 12 h were calculated by one-sample *t*-test of the post-IPA to pre-IPA (**i**) or late to early (**j**) ratio against 1. **k**, Top, structure of the *ATM* gene showing the exons assayed by RT-qPCR (E2, E3, E15 and E21) and the IPA sites detected by 3’ mRNA-seq (blue). Bottom, RT-qPCR quantification of these exons after 12 h treatment with Lurbi, PM54 or THZ531 (10× IC_50_), relative to DMSO. Exons are grouped as pre-IPA (exon 2) and post-IPA (exons 3, 15 and 21). Data are mean ± s.d. of three biological replicates, and *P* values were calculated by two-way ANOVA with Dunnett’s multiple-comparisons test.

**Supplementary Fig. 4.**
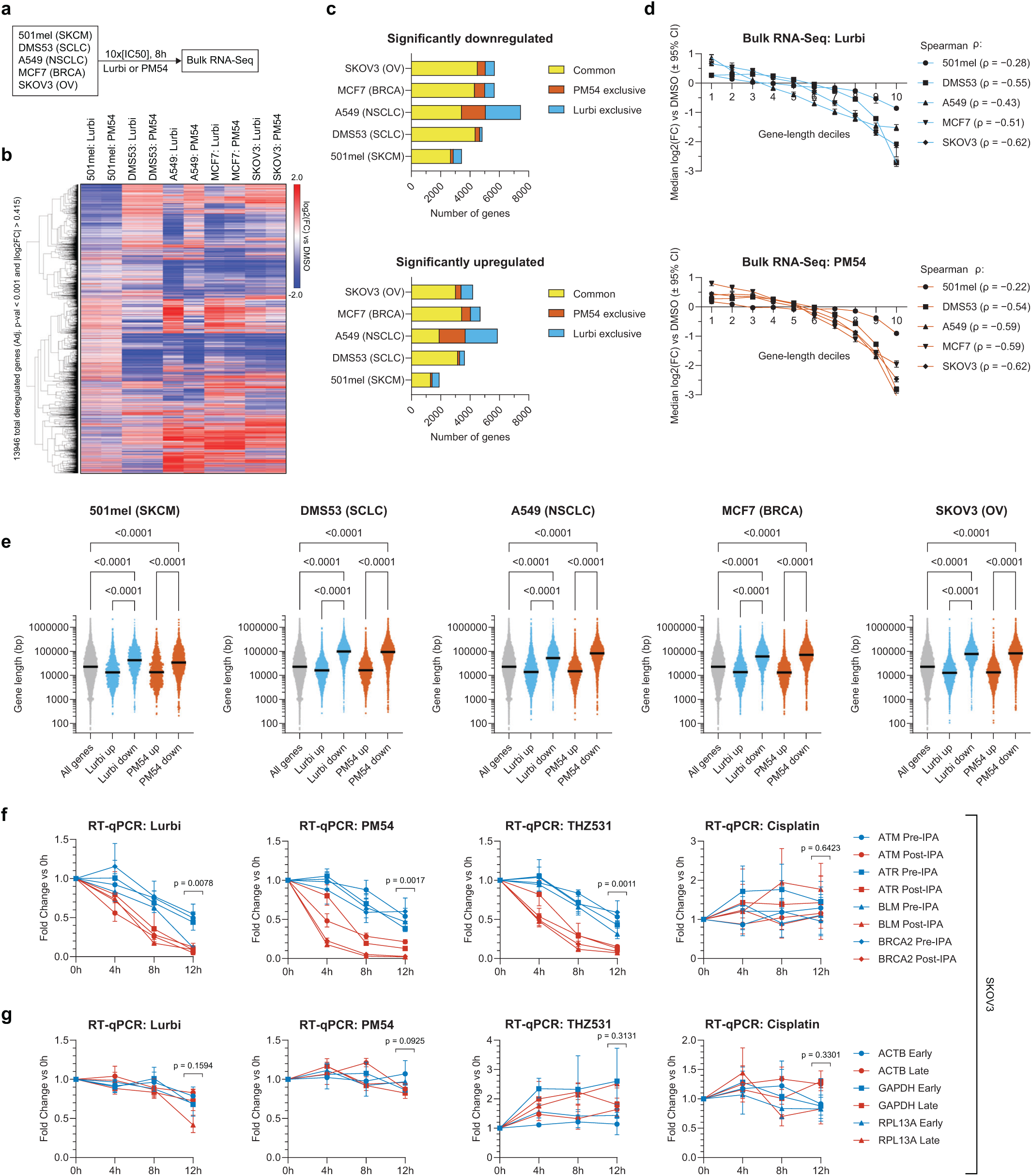
Ecteinascidins drive conserved length-dependent transcriptional repression and premature termination of long transcripts across cancer cell lines. **a**, Schematic of the bulk RNA sequencing experiment for 501mel (SKCM), DMS53 (SCLC), A549 (NSCLC), MCF7 (BRCA) and SKOV3 (OV) cells treated with Lurbi or PM54 at 10× IC_50_ for 8 h (two biological replicates per condition). Protein-coding genes with an adjusted P < 0.001 and |log2(FC)| > 0.415 (fold change < 0.75 or > 1.33 relative to DMSO) were considered significantly deregulated. **b**, Heatmap of the log2(FC) relative to DMSO across all conditions for the 13,946 genes significantly deregulated in at least one condition. **c**, Numbers of significantly downregulated and upregulated genes in each cell line, shared by both drugs or specific to one. **d**, Median log2(FC) with its 95% confidence interval in each decile of increasing gene length. The Spearman correlation between gene length and log2(FC) across all expressed genes is given for each cell line (all *P* < 0.0001). **e**, Violin plots of gene length for all expressed, significantly upregulated and significantly downregulated genes in each cell line. Horizontal lines show the median, and P values comparing downregulated genes against all expressed or upregulated genes were calculated by Kruskal–Wallis test with Dunn’s multiple-comparisons test. **f**,**g**, RT-qPCR time courses in SKOV3 cells treated with Lurbi, PM54, THZ531 or cisplatin (10×IC_50_), measured with primers upstream (pre-IPA, blue) and downstream (post-IPA, red) of IPA sites in *ATM*, *ATR*, *BLM* and *BRCA2* (**f**), or with early and late gene body-targeting primer pairs in the control genes *ACTB*, *GAPDH* and *RPL13A* which do not contain significant IPAs (**g**). Values are relative to 0 h and shown as mean ± s.d. of three biological replicates. *P* values at 12 h were calculated by one-sample *t*-test of the post-IPA to pre-IPA (**f**) or late to early (**g**) ratio against 1.

**Supplementary Fig. 5.**
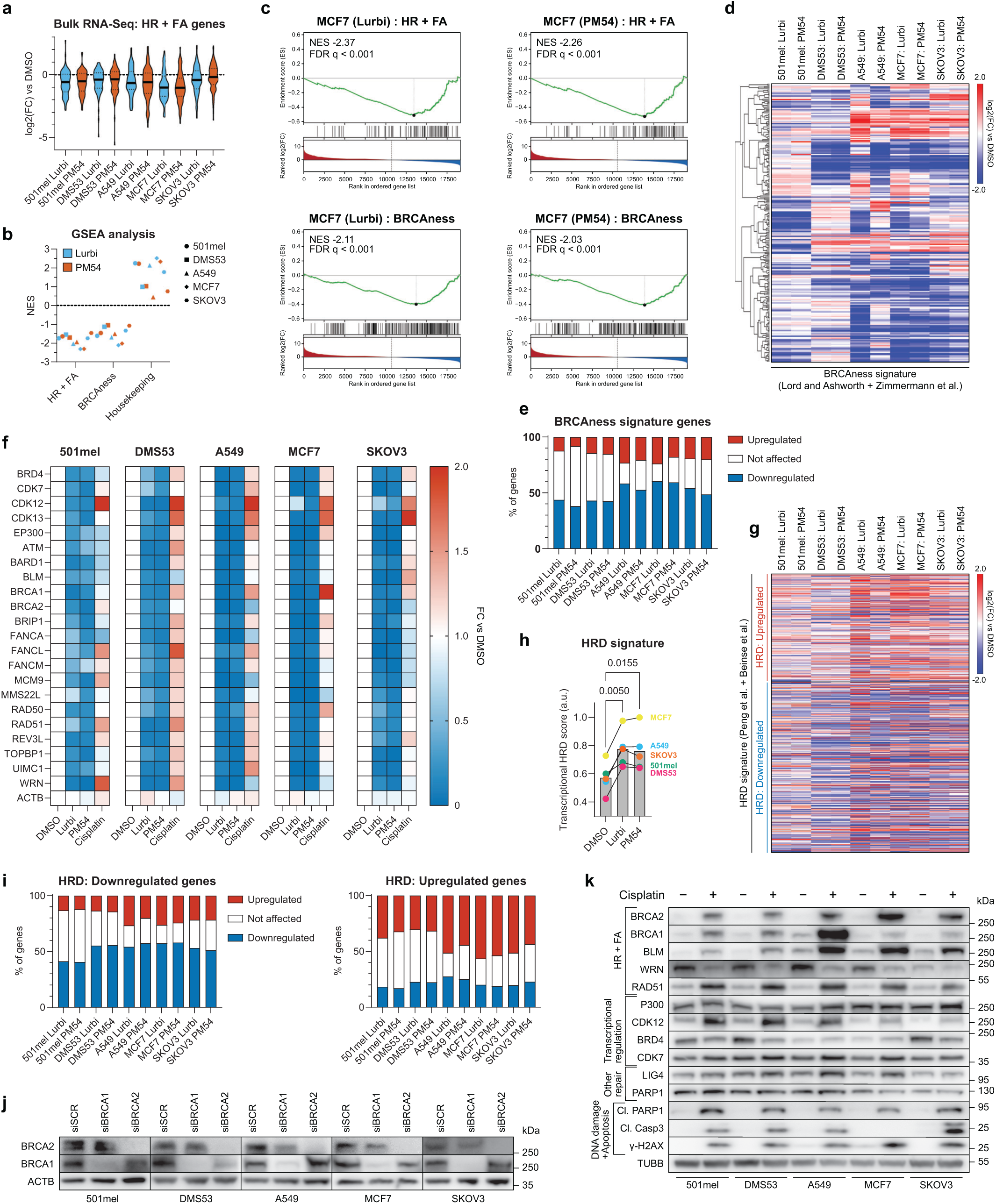
Ecteinascidins, unlike cisplatin, induce a BRCAness and HRD state across cell lines. Bulk RNA-seq data are from the five cancer cell lines (501mel, DMS53, A549, MCF7 and SKOV3) treated with Lurbi or PM54 (10× IC_50_ for 8 h) related to Fig. 4 and **Supplementary Fig. 4**. **a,** Violin plots of the change in expression (log2(FC) vs. DMSO) of HR + FA genes in each condition. Horizontal lines show the median and interquartile range. **b,** Normalized enrichment scores (NES) from gene set enrichment analysis (GSEA) of HR + FA, BRCAness and housekeeping genes for Lurbi and PM54 across the five cell lines. **c,** GSEA enrichment plots for HR + FA and BRCAness genes in MCF7 cells, with NES and false discovery rate (FDR) q values indicated. **d,** Heatmap of log2(FC) vs. DMSO of BRCAness signature genes (curated from Lord and Ashworth; Zimmermann et al.; **Supplementary Table 3**). **e,** Percentage of BRCAness signature genes that are significantly upregulated, not affected or significantly downregulated in each condition. **f,** Heatmaps of RT-qPCR expression of transcriptional regulators, HR + FA genes and HK gene *ACTB* after 12 h of treatment with Lurbi, PM54 or cisplatin (5× IC_50_), shown as mean fold change relative to DMSO (three biological replicates). **g,** Heatmap of log2(FC) vs. DMSO of homologous recombination deficiency (HRD) signature genes (curated from Peng et al.; Beinse et al.; **Supplementary Table 3**), grouped by whether they are down- or upregulated in HR-deficient tumors. **h,** Transcriptional HRD score of each cell line. Bars show the mean of the five cell lines, and P values were calculated by repeated-measures one-way ANOVA with Dunnett’s multiple-comparisons test. A higher score predicts a stronger functional HRD. **i,** Percentage of HRD-down (left) and HRD-up (right) genes that are significantly upregulated, not affected or significantly downregulated in each condition. **j,** Immunoblots confirming siRNA-mediated depletion (72 h) of BRCA1 and BRCA2 for the HR assay in Fig. 4g, with β-actin as a loading control. **k,** Immunoblots of HR and FA proteins, transcriptional regulators, other DNA repair proteins and markers of DNA damage and apoptosis after cisplatin treatment (20 h at 5× IC_50_), with β-tubulin as a loading control. Immunoblots in **j** and **k** are representative of three biological replicates.

**Supplementary Fig. 6.**
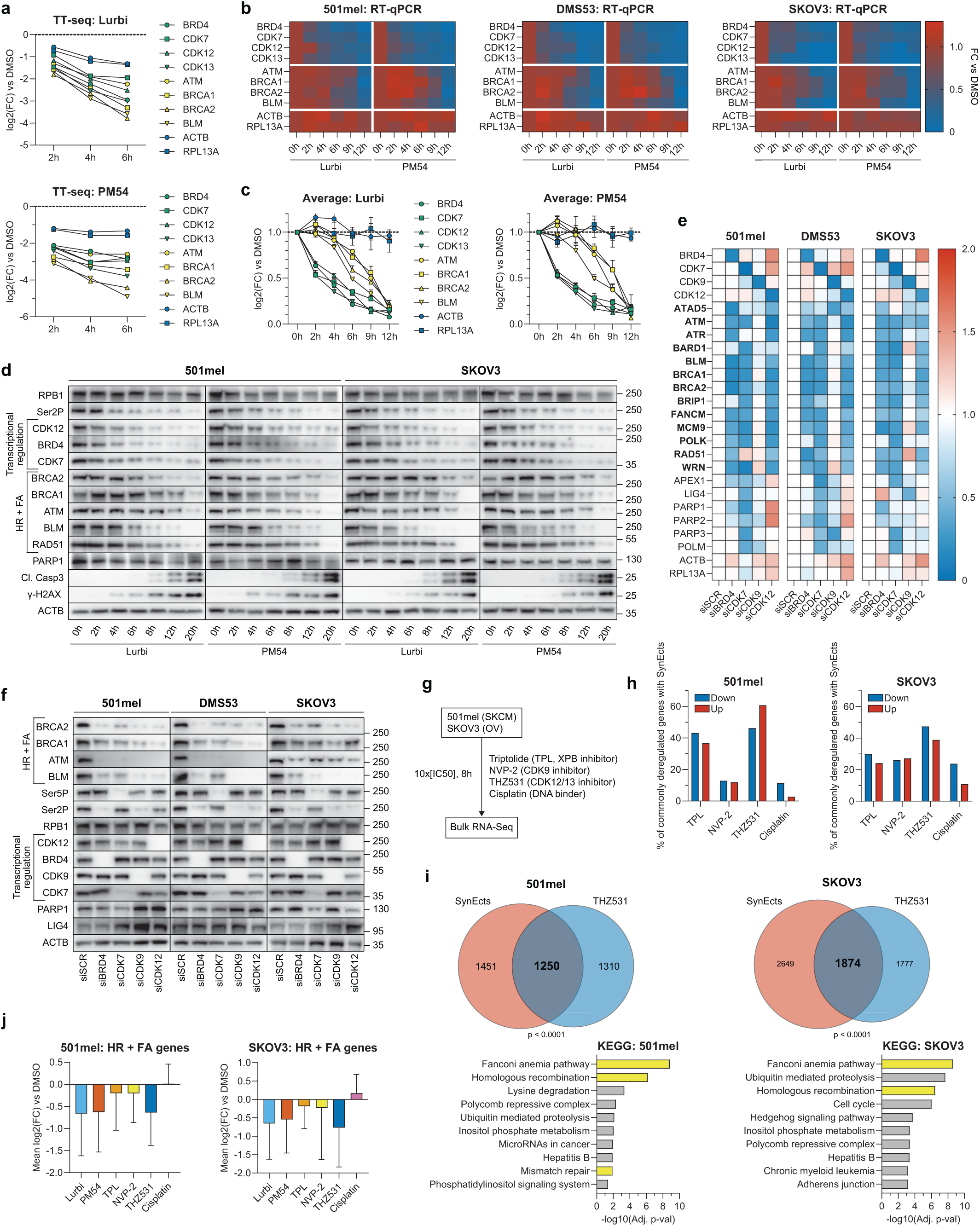
Repression of transcriptional regulators precedes and contributes to ecteinascidin-induced downregulation of HR and FA genes. **a**, TT-seq log2(FC) over time for transcriptional regulators (*BRD4*, *CDK7*, *CDK12* and *CDK13*; green), HR + FA genes (*ATM*, *BRCA1*, *BRCA2* and *BLM*; yellow) and HK genes (*ACTB* and *RPL13A*; blue) in 501mel cells treated with Lurbi (top) or PM54 (bottom). **b**, Heatmaps of RT-qPCR time courses of the same genes in 501mel, DMS53 and SKOV3 cells treated with Lurbi or PM54 (5× IC_50_) for up to 12 h, shown as mean fold change relative to DMSO for three biological replicates. **c**, Mean RT-qPCR fold change relative to DMSO across the three cell lines in **b** at each time point. **d**, Immunoblots over a 20-h time course of Lurbi or PM54 treatment (5× IC_50_) in 501mel and SKOV3 cells, with β-actin as a loading control. **e**,**f**, RT-qPCR (**e**) and immunoblots (**f**) after siRNA-mediated depletion (72h) of BRD4, CDK7, CDK9 or CDK12 in 501mel, DMS53 and SKOV3 cells. RT-qPCR values are mean fold change relative to non-targeting siRNA (siSCR) from three biological replicates. Immunoblots are representative of three biological replicates, with β-actin as a loading control. **g**, Schematic of the bulk RNA sequencing experiment for 501mel and SKOV3 cells treated with the TFIIH/XPB inhibitor triptolide (TPL), the CDK9 inhibitor NVP-2, THZ531 or Cispla at 10×IC_50_ for 8 h (two biological replicates per condition). Protein-coding genes with an adjusted P < 0.001 and |log2(FC)| > 0.415 (fold change < 0.75 or > 1.33 relative to DMSO) were considered significantly deregulated. **h**, Percentage of genes commonly downregulated (Down, blue) or upregulated (Up, red) by both Lurbi and PM54 (labelled SynEcts) that are also significantly downregulated or upregulated by TPL, NVP-2, THZ531 or Cispla. **i**, Top, Venn diagrams showing the overlap between genes commonly downregulated by both ecteinascidins (SynEcts) and by THZ531 in 501mel (left) and SKOV3 (right) cells (P < 0.0001, one-sided hypergeometric test). Bottom, KEGG pathways enriched among the shared genes, with DNA repair pathways highlighted in yellow. **j**, Mean log2(FC) relative to DMSO across HR + FA genes after each treatment in 501mel (left) and SKOV3 (right) cells. Error bars show the s.d. across genes.

**Supplementary Fig. 7.**
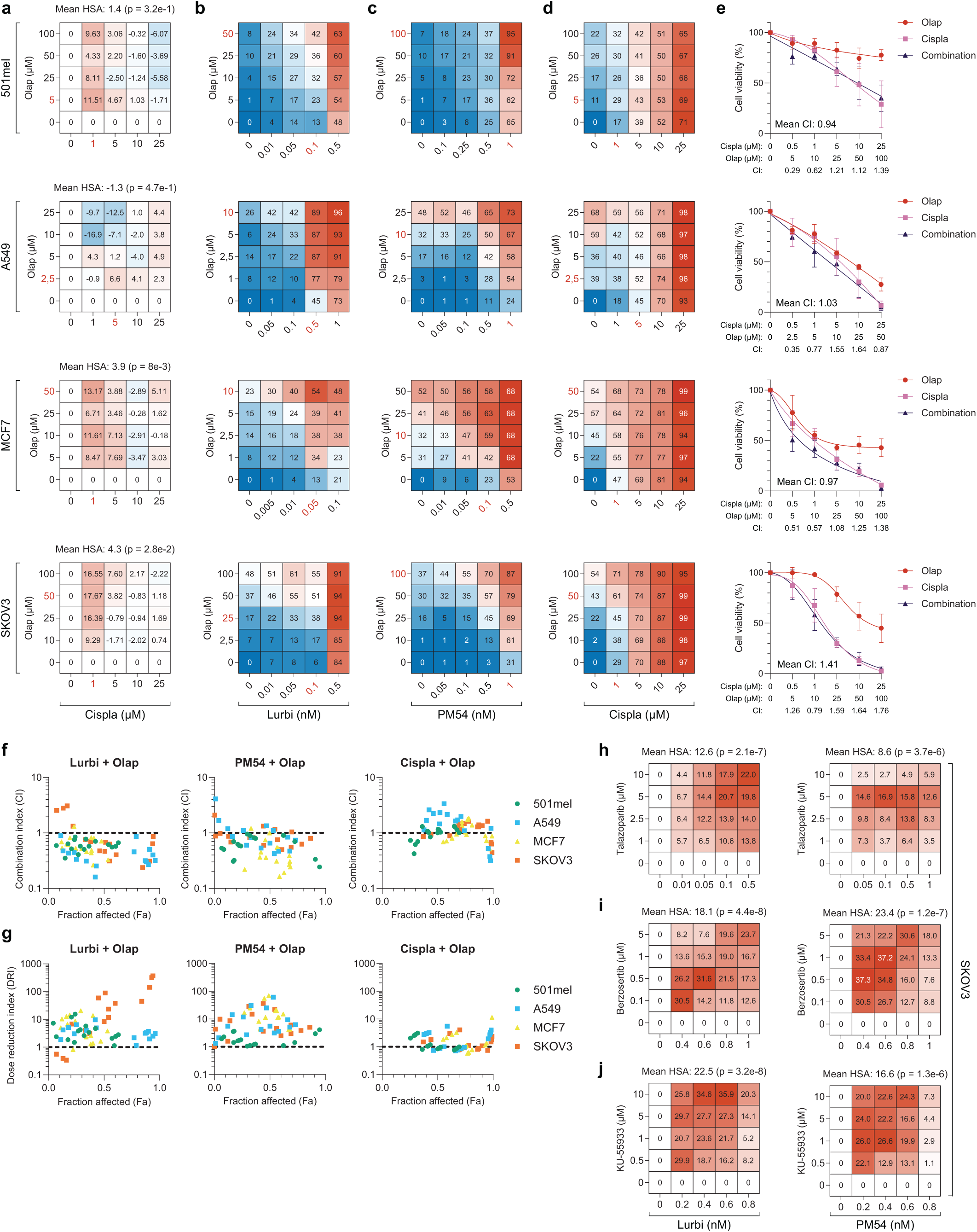
Ecteinascidins synergize with olaparib and other DNA damage response inhibitors. Cell viability was measured after 72 h of treatment, and each matrix shows the mean of three biological replicates. HSA synergy scores and their P values were calculated as in Fig. 5c. **a**, HSA synergy scores for Cispla combined with Olap in 501mel, A549, MCF7 and SKOV3 cells. Doses marked in red are those producing the highest synergy scores and used for subsequent single-dose combination assays. **b**–**d**, Growth inhibition % across the dose matrices for Lurbi (**b**), PM54 (**c**) or Cispla (**d**) combined with Olap. Doses marked in red are those producing the highest synergy scores. **e**, Dose–response curves and combination index (CI) values for cisplatin combined with olaparib, shown as in Fig. 5d. **f**,**g**, Combination index (**f**) and dose-reduction index (DRI; **g**) plotted against the fraction of cells affected (Fa) for each combination and cell line. CI values below 1 indicate synergy, and DRI values above 1 indicate a favorable dose reduction. **h**–**j**, HSA synergy scores in SKOV3 cells for Lurbi or PM54 combined with the PARP inhibitor talazoparib (**h**), the ATR inhibitor berzosertib (**i**) or the ATM inhibitor KU-55933 (**j**).

**Supplementary Fig. 8.**
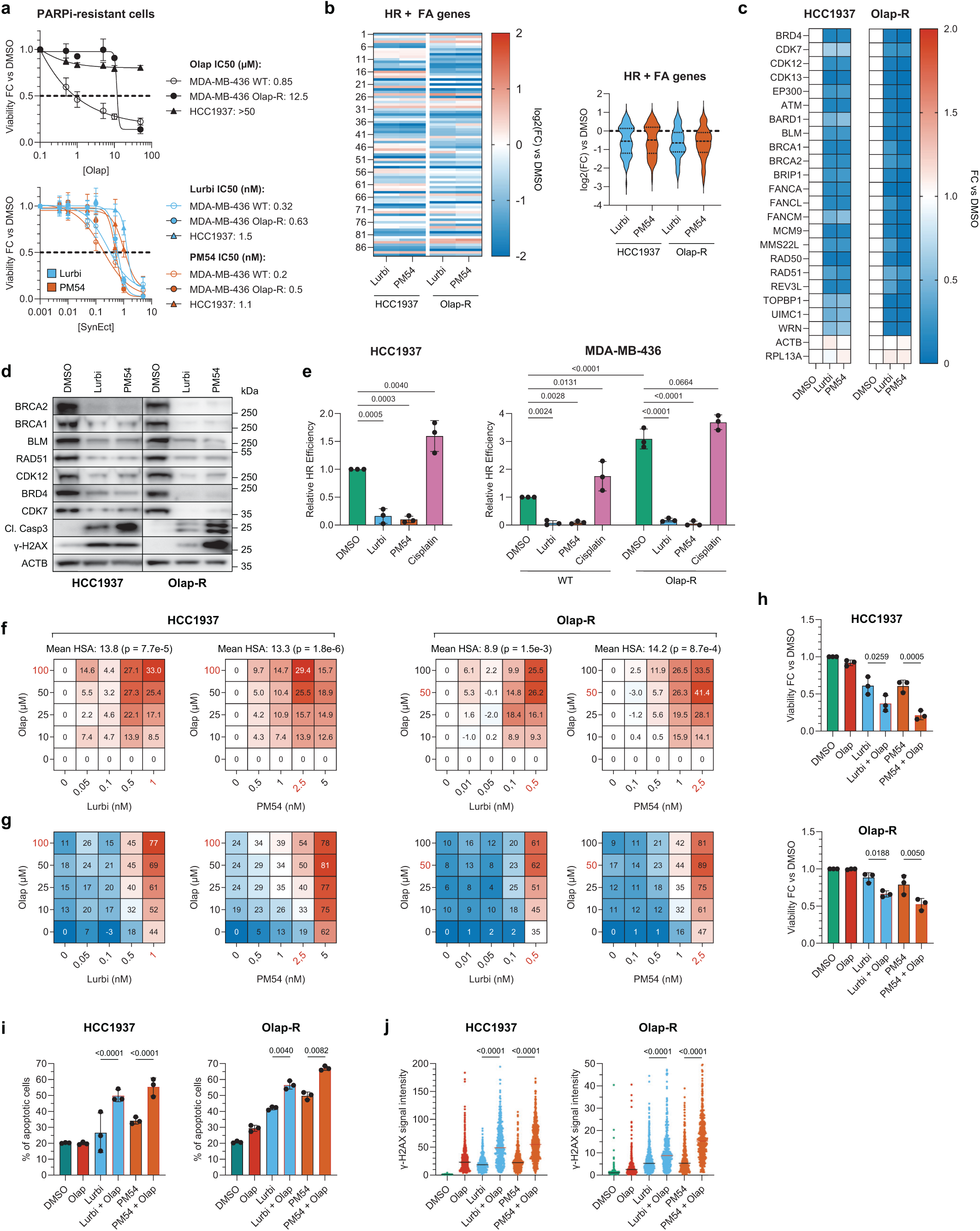
Ecteinascidins repress HR genes and synergize with olaparib in PARP-inhibitor-resistant BRCA1-mutant cells. Experiments were performed in *BRCA1*-mutant MDA-MB-436 cells (labelled WT), their olaparib-resistant derivative (Olap-R, selected by stepwise exposure to olaparib), and *BRCA1*-mutant HCC1937 cells exhibiting intrinsic resistance to PARP inhibitors. All assays were performed in three biological replicates unless stated otherwise. **a**, Dose–response cell viability curves after 72 h of treatment with increasing concentrations of Olap (top), or Lurbi or PM54 (SynEct, bottom). Curves show mean ± s.d., and the IC_50_ is indicated for each cell line and drug. **b**, Change in expression (log2(FC) vs. DMSO) of HR + FA genes measured by bulk RNA-seq after 8 h of treatment with Lurbi or PM54 (10xIC_50_, two biological replicates) in HCC1937 and Olap-R cells, shown as a heatmap (left) and as violin plots (right; horizontal lines show the median and interquartile range). **c**, Heatmaps of RT-qPCR expression of transcriptional regulators, HR + FA genes and HK genes after 12 h of treatment with Lurbi or PM54 (5xIC_50_) shown as mean fold change relative to DMSO. **d**, Immunoblots after 20 h of treatment with Lurbi or PM54 (5xIC_50_), with β-actin as a loading control. **e**, HR efficiency in HCC1937 cells (left) and in parental WT and Olap-R MDA-MB-436 cells (right) measured after 12 h of 5×IC_50_ treatments, relative to DMSO-treated cells, shown as mean ± s.d. *P* values were calculated by one-way ANOVA with Dunnett’s test for HCC1937 cells and by two-way ANOVA with Šidák’s multiple-comparisons test for MDA-MB-436 cells. **f**, Heatmaps of HSA synergy scores for Lurbi or PM54 combined with Olap in HCC1937 (left) and Olap-R (right) cells. Doses marked in red are those producing the highest synergy scores and used for subsequent single-dose combination assays. **g**, Growth inhibition % across the 72-h dose matrices for the combinations in **f**. **h**,**i**, Cell viability measured by crystal violet staining (**h**) and percentage of apoptotic (annexin V-positive) cells (**i**) after 72 h of treatment with Lurbi or PM54, with or without Olap, in HCC1937 and Olap-R cells. Data are mean ± s.d, and *P* values comparing each combination against the respective single-agent treatment were calculated by one-way ANOVA with Tukey’s multiple-comparisons test. **j**, Quantification of nuclear γ-H2AX immunofluorescence signal intensity after 72 h of treatment as in **h,i**. Each dot represents one nucleus (*n* = 441–853 per condition), horizontal lines show the median (with interquartile range), and *P* values were calculated by one-way ANOVA with Tukey’s multiple-comparisons test. Respective drug concentrations used in **h**-**j** corresponded to those found to produce the highest synergy scores in **f**.

**Supplementary Fig. 9.**
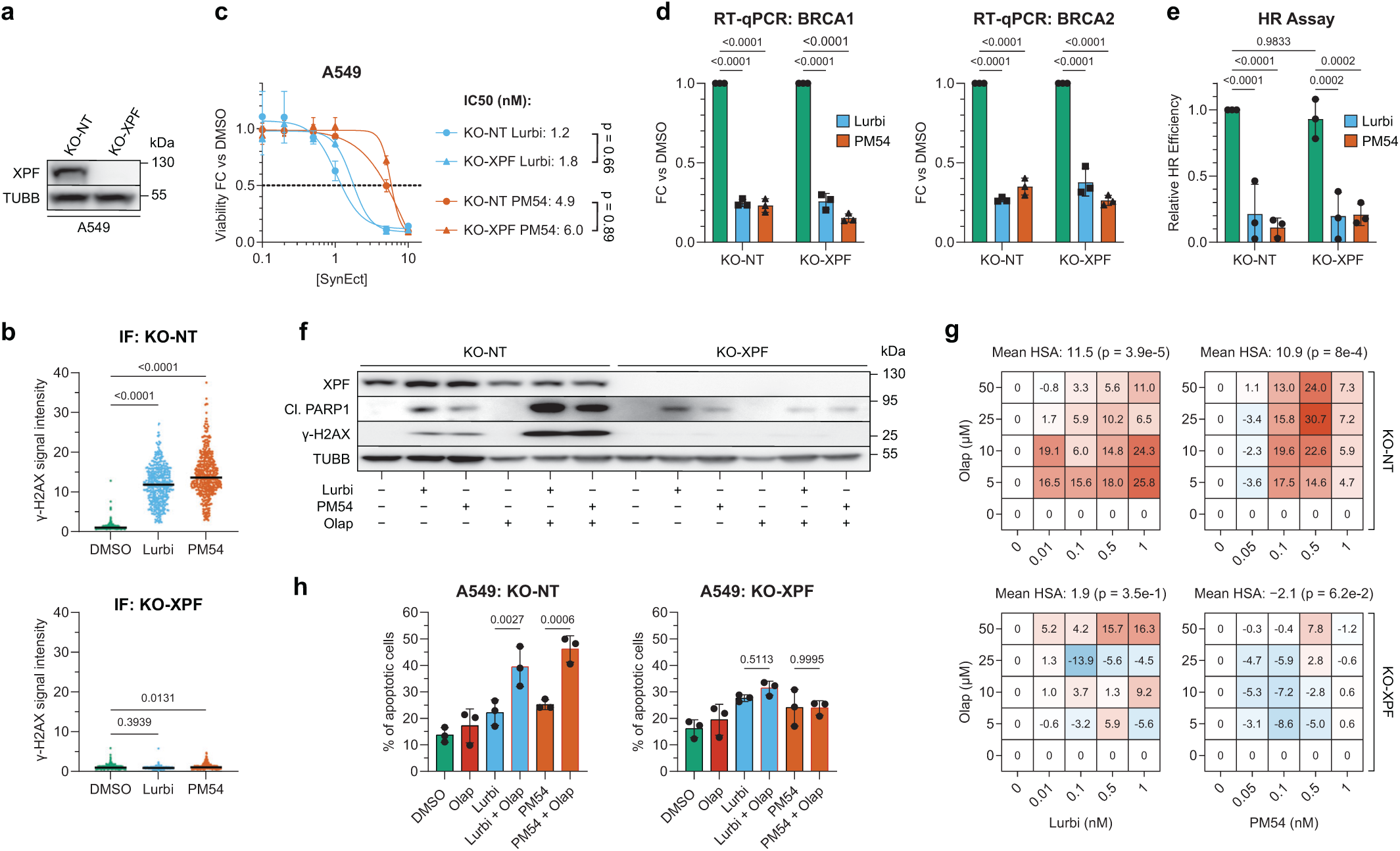
XPF is dispensable for transcriptional repression but required for DNA damage and olaparib synergy. Experiments were performed in CRISPR–Cas9-edited A549 cells expressing a non-targeting control sgRNA (KO-NT) or lacking XPF (KO-XPF). All assays were performed in three biological replicates. **a**, Immunoblot confirming loss of XPF, with β-tubulin as a loading control. **b**, Quantification of nuclear γ-H2AX immunofluorescence signal intensity, relative to DMSO, after treatment with Lurbi or PM54 (0.5×IC_50_ for 72h). Each dot represents one nucleus (*n* = 441–490 per condition), lines show the median, and P values were calculated by one-way ANOVA with Tukey’s multiple-comparisons test. **c**, Dose–response cell viability curves after 72 h of treatment with increasing concentrations of Lurbi or PM54 (SynEct). Curves show mean ± s.d., and the half-maximal inhibitory concentration (IC_50_) is indicated for each cell line. The IC_50_ values of KO-NT and KO-XPF cells are not significantly different (extra-sum-of-squares F test). **d**, RT-qPCR quantification of *BRCA1* (left) and *BRCA2* (right) expression after treatment with Lurbi or PM54 (12h treatments at 5×IC_50_), relative to DMSO. *P* values were calculated by two-way ANOVA with Dunnett’s multiple-comparisons test. **e**, HR efficiency measured after 12 h of 5×IC_50_ treatments. Values are relative to DMSO and shown as mean ± s.d.. *P* values were calculated by two-way ANOVA with Šidák’s multiple-comparisons test. **f**, Immunoblots after 72 h treatments with Lurbi or PM54 (0.5×IC_50_) and 25 µM olaparib, alone or in combination, with β-tubulin as a loading control. **g**, Heatmaps of HSA synergy scores for Lurbi (left) or PM54 (right) combined with Olap in KO-NT (top) and KO-XPF (bottom) cells. **h**, Percentage of apoptotic (annexin V-positive) cells, after 72 h treatments with Lurbi or PM54 (0.5×IC_50_) and 25 µM olaparib, alone or in combination. *P* values comparing each combination against the respective single-agent treatment were calculated by one-way ANOVA with Tukey’s multiple-comparisons test.

